# A gut-bladder axis primes bladder complement responses exploited by uropathogenic *E. coli*

**DOI:** 10.64898/2026.12.10.772643

**Authors:** Benjamin S. Olson, Xinyang Qian, Yangqing Peng, Lan Zhang, Devina Puri, Drishya Iyer, Xianbin Tian, Seongmi K. Russell, Karen W. Dodson, Henry L. Schreiber, Thomas J. Hannan, Xiaobo Wu, John P. Atkinson, Jiayin Wang, Gwendalyn J. Randolph, Andrew L. Kau, Ashlee M. Earl, Meng Wu, Scott J. Hultgren

## Abstract

Approximately 50–60% of women will experience a urinary tract infection (UTI) in their lifetime, yet host determinants of susceptibility remain poorly defined. We show a microbiota-dependent gut-bladder axis regulates bladder complement expression and is hijacked by uropathogenic *E. coli* (UPEC) during UTI pathogenesis. Compared to germ-free (GF) mice, microbiota colonized animals exhibited increased UPEC burden, intracellular bacterial community (IBC) formation, and uroepithelial exfoliation during infection. Single-cell RNA sequencing, flow cytometry, and 3D-imaging in gnotobiotic mice, with bladder organoid studies identified complement C3 as a microbiota-induced bladder factor that promotes UPEC invasion and IBC formation. Human microbiotas, stratified by C3-inducing capacity, conferred differential susceptibility to UPEC infection when transplanted into GF mice, demonstrating that gut microbial composition determines bladder complement activity that can be exploited by bacteria in a distal organ.

## Main Text

Urinary tract infections (UTIs) are among the most common bacterial infections worldwide and account for approximately 15% of antibiotic prescriptions in the United States (*1*). Accordingly, UTIs are increasingly associated with death due to antimicrobial resistant pathogens (*2*), underscoring a need for more effective therapies. Even when infections are successfully treated, recurrence is frequent: ∼25% of women experience a recurrent UTI (rUTI) within six months of an initial episode, and many develop persistent, frequent infections (*3*). Why some women experience a single acute infection whereas others develop lifelong susceptibility remains unclear, highlighting a major gap in understanding host determinants of UTI risk.

The gut microbiota exerts broad effects on host physiology, including regulation of immune responses at distal mucosal sites (*4–6*). Notably, women with rUTI exhibit gut microbial dysbiosis characterized by reduced diversity and depletion of butyrate-producing taxa (*7*), suggesting that altered intestinal microbial composition may contribute to recurrent infection. Since microbiota composition varies substantially among individuals and is a major determinant of immune function, such variation may also contribute to differences in susceptibility to UTI across the population.

To test whether gut microbial composition influences UTI susceptibility, we used gnotobiotic mouse models and found that the presence and composition of the gut microbiota modulate susceptibility to UTI by altering bladder epithelial immune states. Single-cell RNA sequencing identified gut microbiota -dependent epithelial responses in the bladder during UPEC infection, revealing complement signaling as a dominant pathway with marked upregulation of complement component C3. This was validated using gnotobiotic C3-reportor mice and 3D imaging of whole-mount bladder tissue. Functional studies in bladder organoids demonstrated that C3 enhances UPEC invasion and intracellular bacterial community formation. Transplantation of human microbiotas stratified by fecal C3-inducing capacity conferred differential induction of bladder C3 expression and susceptibility to UTI, demonstrating that inter-individual microbial variation establishes distinct bladder C3 states that shape early UTI pathogenesis. Together, these findings extend the concept of mucosal immune conditioning by the intestinal microbiota at anatomically distant organs. The holistic view of UTI provided by this study promises to open new opportunities of therapeutic development by targeting the commensal microbiota and its associated pathways.

## Gut microbiota colonization increases host susceptibility to acute bladder infection

To test whether gut microbiota colonization alters susceptibility to UTI, germ-free (GF) C57BL/6 mice were colonized with cecal contents from specific-pathogen-free (SPF) C57BL/6 mice (GF^SPF^) by oral gavage or administered sterile phosphate buffered saline (PBS) as a control (GF^PBS^) (Fig. 1A). Three weeks after colonization, fecal 16S rRNA gene sequencing confirmed stable colonization and compositional similarity to the donor microbiota (Fig. 1B-C, fig. S1, data S1). Mice were then infected transurethrally with 10⁷ CFU of the cystitis UPEC isolate UTI89 (kanamycin-resistance marked) (Fig. 1A). At 6-hours post-infection (hpi), microbiota-colonized mice (GF^SPF^) exhibited >10-fold higher UPEC bacteriuria than GF^PBS^ controls, a difference that persisted at 24 hpi (Fig. 1D). Bladder tissue titers continued to trend higher in the GF^SPF^ mice (∼2-fold) at 6hpi while kidney titers were equivalent (fig. S2A-B).

**Figure 1.**
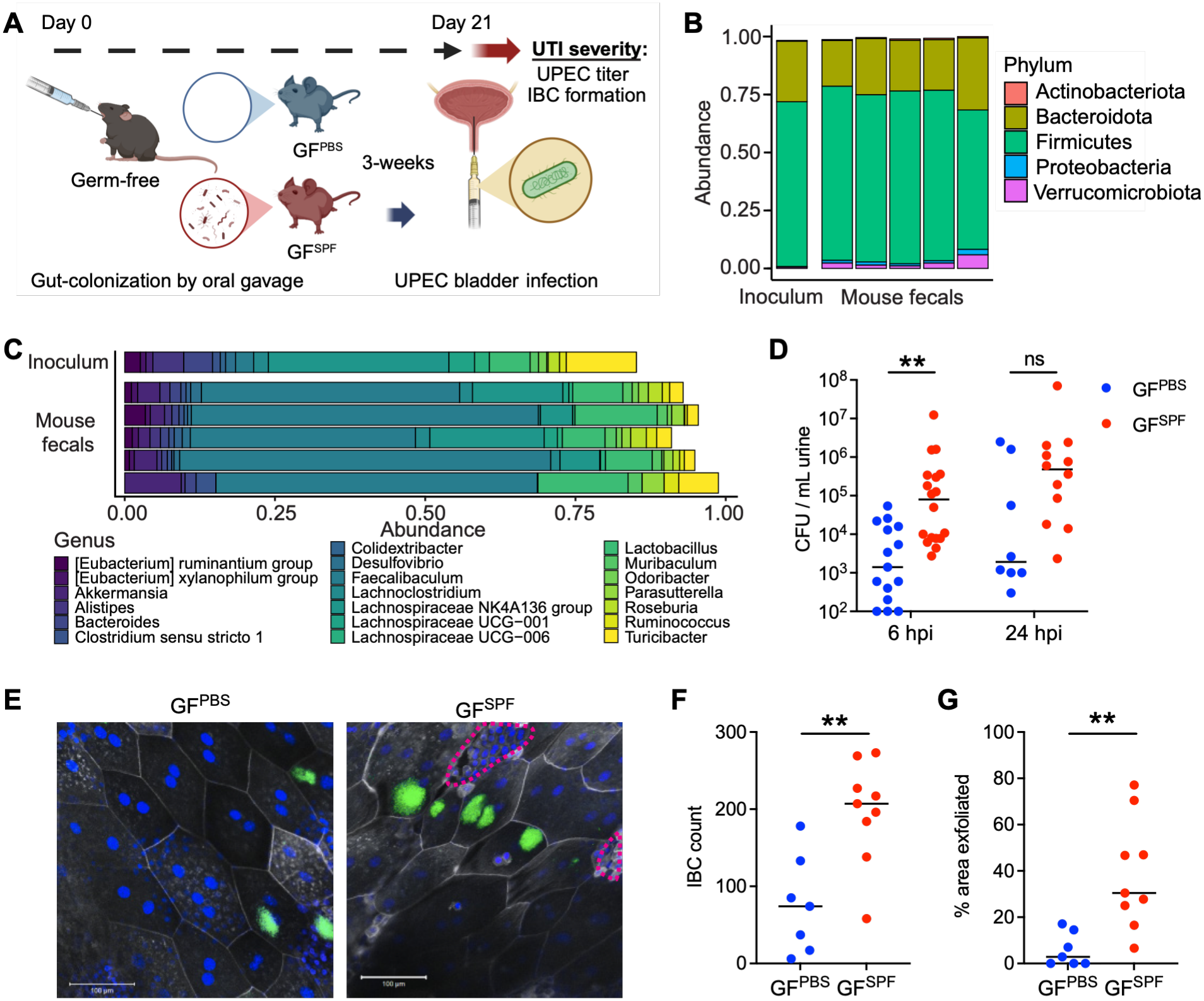
Microbiota colonization alters bladder infection outcome. **(A)** Experimental scheme: Microbiota transplant was performed by oral gavage and animals were given 3-weeks to stabilize before a trans-urethral infection with UTI89. **(B** and **C)** Summary 16S fecal colonization results from a representative experiment. Relative abundance plotted by at the (B) phylum level and (C) genus level. **(D)** Recovered CFUs from the urine of infected animals. **(E)** Fluorescent confocal microscopy of representative images from the GF^PBS^ and GF^SPF^ animals. Pseudo-colors: Green-GFP; UTI89, White-Phalloidin; Actin, Blue-DAPI; DNA. Exfoliated regions (traced in magenta) can be seen on the GF^SPF^ image where the absence of large multi-nucleate umbrella cells reveals underlying mono-nucleate epithelial cells. **(F)** IBCs quantified by count from splayed bladders. **(G)** Exfoliated regions calculated by percent of area by tracing missing umbrella cells. Statistical analyses performed with non-parametric Mann-Whitney U-test; ** indicates P-value <0.01. Multiple comparisons used adjusted P-values Holm-Šídák method.

In conventionally raised C57BL/6 mice, UPEC invades superficial umbrella cells via type 1 pili and rapidly replicate to form transient intracellular bacterial communities (IBCs) that disperse within 6–12 hours to invade neighboring cells, driving early pathogenesis (*8, 9*). Host defense to early infection includes exfoliation of the superficial umbrella layer, which is thought to limit bacterial expansion (*10*). To determine whether the gut microbiota influences these early epithelial events, we infected GF^SPF^ and GF^PBS^ mice with green-fluorescent protein (GFP)-expressing UTI89 and visualized IBCs at 6 hpi by wholemount confocal imaging. GF^SPF^ mice exhibited a significant increase in IBC formation compared to control GF^PBS^ mice (median IBCs per half-bladder 207 vs. 74, respectively) (Fig. 1E-F). In parallel, GF^SPF^ showed approximately three-fold greater exfoliation of superficial facet cells (Fig. 1G), consistent with enhanced epithelial turnover and tissue perturbation. Together, these findings demonstrate that gut microbiota colonization increases susceptibility to acute bladder infection by promoting early epithelial vulnerability to UPEC invasion and intracellular expansion.

## Gut microbiota colonization alters the bladder epithelial cell transcriptional profile

The increased IBC formation in GF^SPF^ mice suggested that gut microbiota colonization alters bladder epithelial states to influence susceptibility to UPEC infection. To test this, we performed single-cell RNA-sequencing (scRNA-seq) on bladder epithelial cells isolated from the GF^PBS^ and GF^SPF^ gnotobiotic mice, with or without UTI89 infection at 6 hpi. Uniform manifold approximation and projection (UMAP) analysis of 10,316 bladder epithelial cells (pooled from 8 mice, 2 replicates per experimental group) identified six transcriptionally distinct bladder epithelial cell clusters (BEC1-6) (Fig. 2A-B).

**Figure 2.**
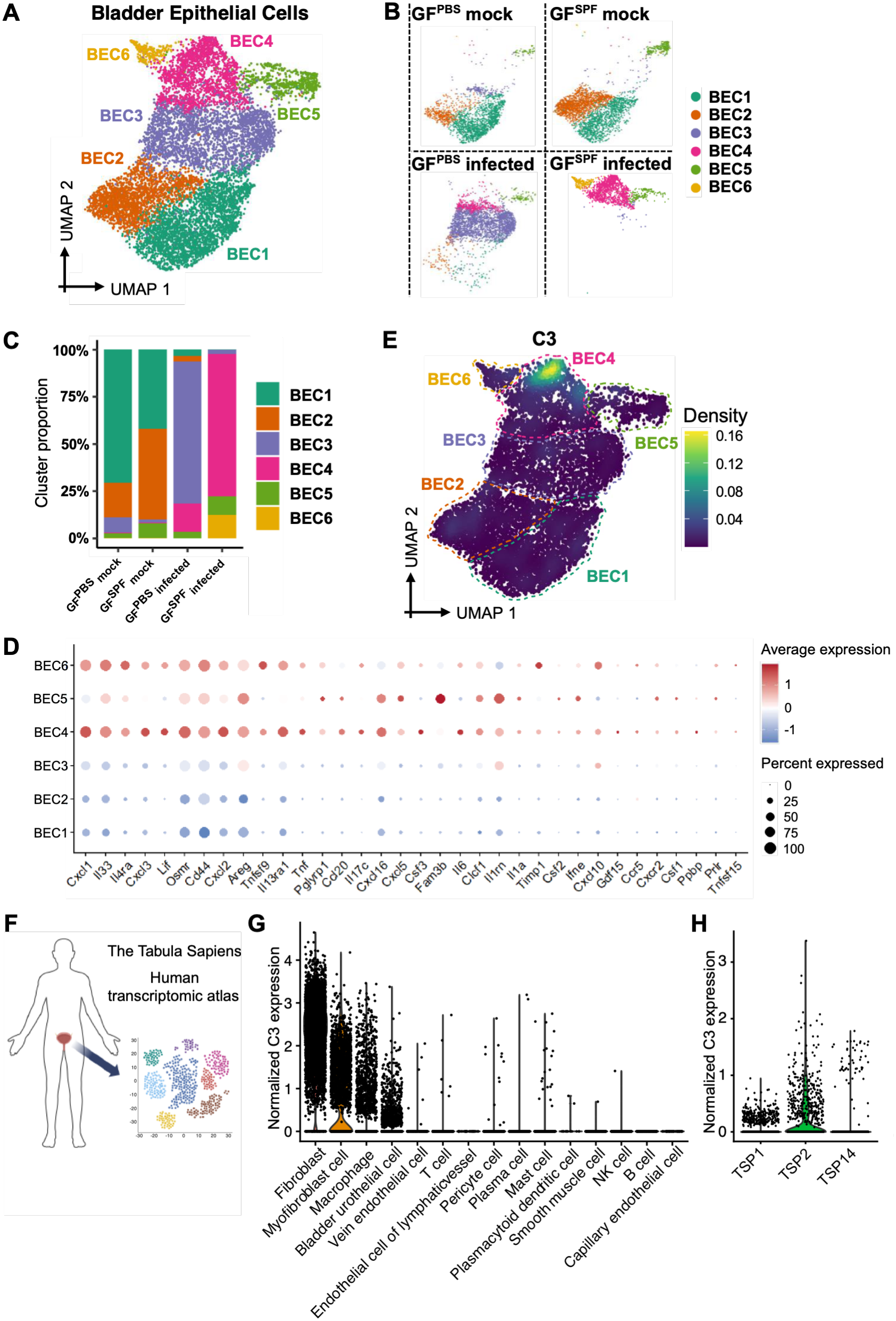
Microbiota-dependent shift in bladder epithelial cell states and C3 expression. **(A)** UMAP analysis of bladder epithelial cells (n=10,316) from four experimental groups (2 animals per group). (B) UMAP embedding of single cells, split by experimental group, showing the distribution of cells from GF^PBS^ and GF^SPF^ mice with or without infection. **(C)** Stacked bar plot quantifying the relative abundance of each BEC subtype across experimental conditions. **(D)** Dot plot depicting scaled expression levels and the percentage of expressing cells for selected cytokine and chemokine genes across the six BEC subtypes. Dot size corresponds to the percentage of cells expressing the gene, and color intensity represents the scaled average expression level. **(E)** UMAP feature plot of C3 expression, showing enrichment in the BEC4 cluster. **(F)** Experiment scheme of reanalysis of The Tabula Sapiens (*16*) for complement C3 expression in human bladder cells. **(G)** *C3* expression across major human bladder cell types, including urothelial cells. **(H)** Donor-to-donor variability in *C3* expression within bladder urothelial cells in the Tabula Sapiens dataset.

In uninfected mice (mock-infection with sterile PBS), BEC1 and BEC2 predominated across both GF^PBS^ and GF^SPF^ groups (Fig 2C). Based on canonical marker expression, BEC1 corresponded to intermediate and terminal facet epithelial cells with predominant expression of uroplakins (*Upk1a*, *Upk2*, and *Upk3a/b*) and cytokeratin-20 (*Krt20*). BEC2 exhibited a basal cell-like signature characterized by cytokeratin-5 (*Krt5*) expression. BEC1 and BEC2 displayed graded epithelial cell marker expression, consistent with urothelial plasticity (fig. S3A). Notably, microbiota-colonized mice (GF^SPF^) showed a relative enrichment of BEC2 compared to controls (GF^PBS^) (Fig. 2C), indicating a microbiota-dependent shift in epithelial state. Differential expression analysis of uninfected bladder epithelial cells identified 1,702 genes that differed between GF^PBS^ and GF^SPF^ mice with few having considerable magnitude change (96 genes with log2-fold change >1) (fig. S4, data S2). Although modest in magnitude of individual changes (log2 fold-change <0.5), a coordinated reduction in uroplakin gene expression (*Upk1a, Upk1b, Upk2, Upk3a,* and *Upk3b*) was observed in GF^SPF^ mice; consistent with the relatively fewer BEC1 cells (Fig. 2C). Given that UPEC binds mannosylated uroplakin residues via FimH (*11*), the increased UPEC infection observed in GF^SPF^ mice is unlikely to be explained by increased canonical attachment sites.

Infection profoundly reshaped epithelial transcriptional profiles in both the GF^PBS^ and GF^SPF^ groups, characterized by the loss of BEC1 and BEC2, and the emergence and expansion of infection-associated clusters BEC3, BEC4, and BEC6 (Fig. 2B-C). Categorization of cell-type clusters by expression was impractical during infection, since each cluster expressed markers of basal, intermediate, and facet epithelial cells (fig. S3B). While infected GF^PBS^ mice showed primarily expansion of BEC3, colonized mice (GF^SPF^) exhibited a pronounced shift toward the infection-specific cluster BEC4 (Fig. 2C). Differential gene expression analysis of BEC4 versus BEC3 identified 6058 significant differentially expressed genes (adjusted-P <0.01), with expression of 449 genes enriched in BEC4 and 858 genes enriched in BEC3 (log2 fold-change >1) (fig. S5A, data S3). BEC4 was highly enriched for inflammatory mediators, including *Cxcl1, Csf3,* and *Il6,* cytokines previously identified as markers for severe chronic cystitis in susceptible mouse models (*12*) (Fig. 2D), indicating a heightened epithelial inflammatory response in GF^SPF^ animals. Gene set enrichment analysis (GSEA) identified the innate immune complement system as one of the more significantly enriched gene sets in BEC4, compared to BEC3 (fig. S5B). Notably, complement component C3 was strongly up-regulated in BEC4 (log2fold-change: 2.93; *adjusted-P* = 3.49E-24) (Fig. 2E), along with regulatory components such as *Cd55* (log2fold-change: 0.86; *adjusted-P* = 6.89E-87, fig. S5C). These findings are consistent with prior observations that complement expression of *C3*, *Cfb*, and *Cd55* are upregulated in urothelial cells proximal to IBCs (*13*). Local bladder complement has been proposed to play an important role in urinary tract healthy (*14, 15*). To assess complement system gene expression in the human bladder, we analyzed scRNA-Seq data from the Tabula Sapiens atlas, comprising 23,422 bladder cells from adult donors without reported bladder disease or infection (*16*). Human bladder epithelial and stromal cells expressed multiple complement components, including the central complement factor C3 and alternative pathway components *CFB* and *CFD*, whereas *C1Q* expression was enriched in myeloid populations, similar to observations in the gut (Fig. 2F–H, fig. S6) (*17*). Multiple bladder cell populations, including urothelial cells, expressed *C3* (Fig. 2G), with expression varying substantially across donors (Fig. 2H). Collectively, these data indicates that gut microbiota colonization primes the bladder epithelium for amplified complement and inflammatory responses during UPEC infection.

## Microbiota-driven complement expression enhances epithelial invasion by UPEC

The colonization-dependent induction of complement genes, particularly C3, suggested that gut microbiota regulate baseline epithelial complement levels that influence susceptibility to UPEC invasion and IBC formation. To test this, we rederived C3-reporter mice (C3^IRES-tdTomato^ C57BL/6) (*18*) under GF conditions, enabling direct quantification of C3 expression in the bladder. GF C3-reporter mice (C3tdt-GF) were colonized with SPF microbiota (C3tdt-GF^SPF^) or administered sterile PBS (C3tdt-GF^PBS^) (Fig. 3A), and subsequently infected transurethrally with UTI89 as in Fig. 1A. Colonized C3-reporter mice (C3tdt-GF^SPF^) recapitulated the heightened infection phenotype observed in the non-reporter C57BL/6 animals, exhibiting increased urine and bladder bacteria burdens at 6 hpi, compared to controls (fig. S7A).

**Figure 3.**
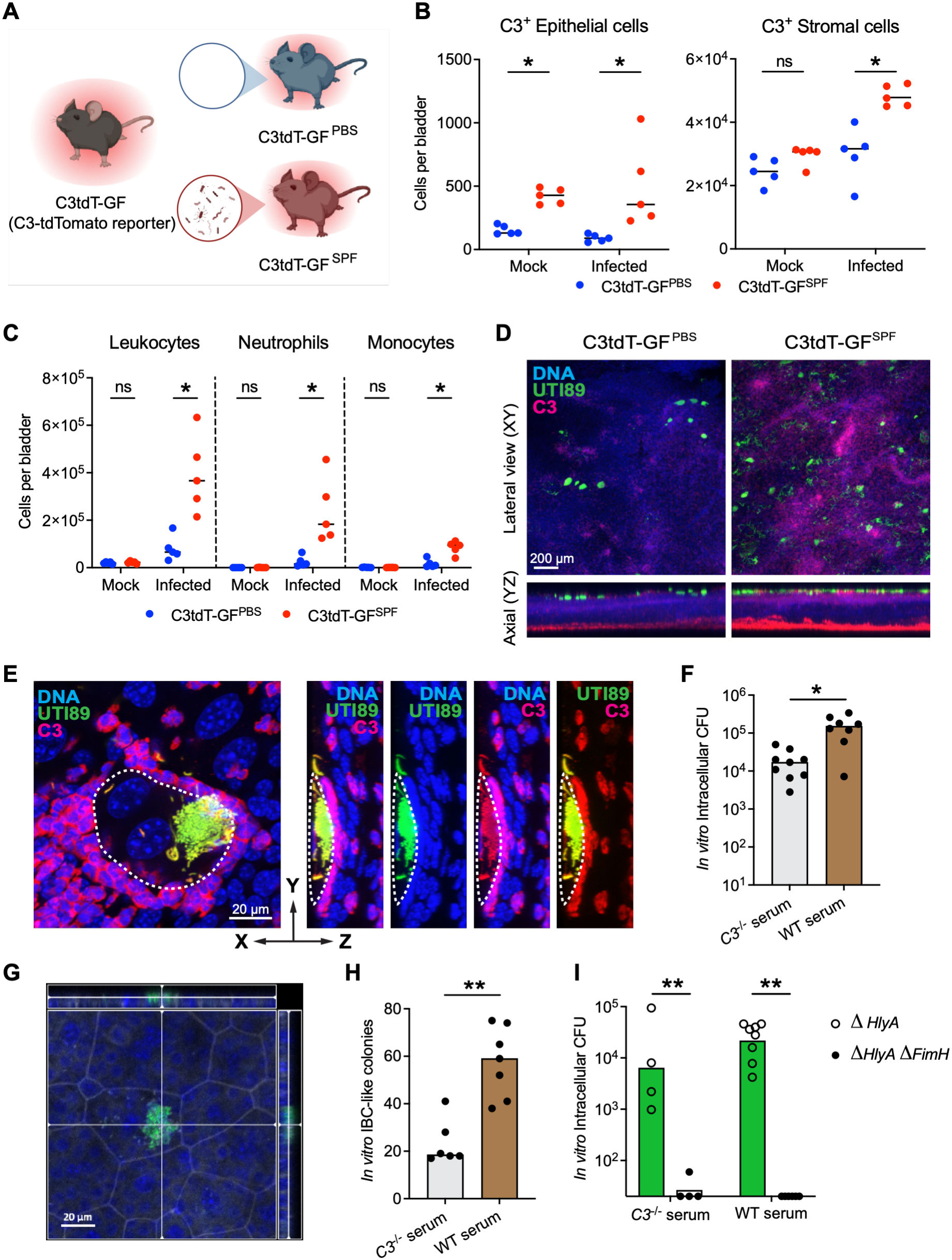
Microbiota-dependent bladder C3 expression impacts susceptibility to infection. **(A)** Experimental scheme: Bladder *C3* expression was assessed in germ-free C3 tdTomato reporter mice colonized with SPF microbiota or PBS control. **(B-C)** Flow cytometry analysis of gnotobiotic mouse bladders showing **(B)** *C3*-expressing epithelial (EpCAM^+^) and stromal (PDPN^+^) cells and **(C)** CD45^+^ leukocyte and myeloid cells in the gnotobiotic mouse bladders. **(D-E)** 3D-confocal microscopy depicting biogeography of C3 expression. **(D)** 10X composite images showing lateral views (50 μm composite of the bladder surface) and axial views (composite of the full image volume). **(E)** 40X image depicting co-localization of UTI89 with local C3 within a single urothelial cell IBC. Dashed line indicates the approximate urothelial cell boundary. **(F)** Bacterial CFUs recovered from *in vitro* urothelial cells following gentamicin treatment and UTI89 pre-incubation in mouse serum. (n=3 biological replicates from three independent SPF mice). **(G)** Representative 40X confocal z-stack image of an IBC-like colony within an *in vitro* uroepithelial cell. Pseudocolor: UTI89:GFP; green, DAPI; blue, F-actin; white. **(H)** Enumeration of IBC-like colonies from infected urothelial transwell cultures. **(I)** C3 enhanced invasion is dependent on UTI89’s FimH adhesin (See methods for *ΔHlyA* rationale). Statistical analyses: Mann-Whitney U-test. Multiple comparisons: Holm-Šídák method; P-values *; <0.05, **; <0.01.

Flow cytometric analysis revealed that, even in the absence of infection, microbiota-colonized mice (C3tdt-GF^SPF^) exhibited more than a two-fold increase in C3^+^ bladder epithelial cells relative to GF controls (C3tdt-GF^PBS^) (Fig. 3B). This difference persisted during infection, consistent with single-cell transcriptomic data (Fig. 2E). C3^+^ stromal cells were also increased in colonized mice, particularly following UPEC challenge (Fig. 3B), indicating multiple tissue-resident sources of complement C3.

We also assessed differences in immune cell recruitment in the bladders of the C3tdt-GF^PBS^ and C3tdt-GF^SPF^ mice. Under mock-infection conditions, total CD45^+^ cell numbers were comparable between groups (Fig. 3C). However, during UPEC bladder infection, C3tdt-GF^SPF^ mice exhibited >4-fold more CD45^+^ cells in the bladder compared to the C3tdt-GF^PBS^ controls. The majority of these infiltrating CD45^+^ cells were CD11b^+^ myeloid cells, predominantly neutrophils (∼60% of CD45^+^ cells in C3tdt-GF^SPF^), followed by monocytes (∼20%) (Fig. 3C, fig. S7B). These myeloid populations also expressed high levels of C3^+^ (fig. S7C), providing an additional bladder complement source. The increased myeloid recruitment in colonized mice aligns with their higher bacterial burden and elevated local immune activation in GIT-colonized mice (C3tdt-GF^SPF^). Collectively, these findings indicate that microbiota colonization primes the bladder for heightened complement expression and myeloid recruitment.

Three-dimensional confocal imaging of whole-mount infected bladders revealed widespread C3 expression across bladder cell populations, with markedly more C3^+^ cells in colonized mice than in germ-free controls (Fig. 3D, fig. S8, movies S1-S2). During infection, C3 expression colocalized with GFP-labeled IBCs, with infected umbrella cells exhibiting strong C3 reporter signal compared to adjacent uninfected cells (Fig. 3E), supporting a direct association between local complement expression and sites of bacterial invasion.

Previous studies have shown that *E. coli* can be opsonized by complement C3 and exploit complement receptors to invade kidney proximal tubular epithelial cells (*19–22*). To determine whether C3 opsonization of UPEC directly enhances bladder epithelial invasion, we used a differentiated urothelial organoid system (*23*). GFP-expressing UTI89, grown under type 1 pili inducing conditions and pre-incubated with serum from wildtype or *C3* deficient mice, was used to infect differentiated epithelial cell cultures. Following gentamicin treatment, intracellular bacterial quantification revealed ∼10-fold greater invasion with C3-opsonized bacteria (Fig. 3F). Whole-mount imaging confirmed increased IBC-like bacterial aggregates in cultures infected with C3-opsonized UTI89 (Fig. 3G–H). This effect was FimH dependent, as a *ΔfimH* UTI89 mutant strain failed to invade regardless of C3 opsonization (Fig. 3I). Collectively, these findings demonstrate that microbiota-driven increases in baseline bladder C3 levels enhance UPEC invasion and intracellular community formation, identifying bladder complement as a key determinant of infection susceptibility.

## Human microbiota composition modulates bladder susceptibility through the gut–bladder axis

To determine whether inter-individual variation in the human gut microbiota influences bladder susceptibility through C3-dependent mechanisms, we colonized germ-free C3 reporter mice (C3tdt-GF) with fecal microbiota from human donors enrolled in a longitudinal clinical study (Fig. 4A) (see methods). Donor samples were stratified by fecal C3 concentration, selecting one high-C3 and one low-C3 donor to generate C3tdt-GF^C3:High^ and C3tdt-GF^C3:Low^ mice. Fecal C3 was used for stratification based on prior findings that it reflects microbiota-driven GIT luminal complement production (*17*) and may serve as a noninvasive proxy for the microbiota’s capacity to induce local C3 expression at distal mucosal sites.

**Figure 4.**
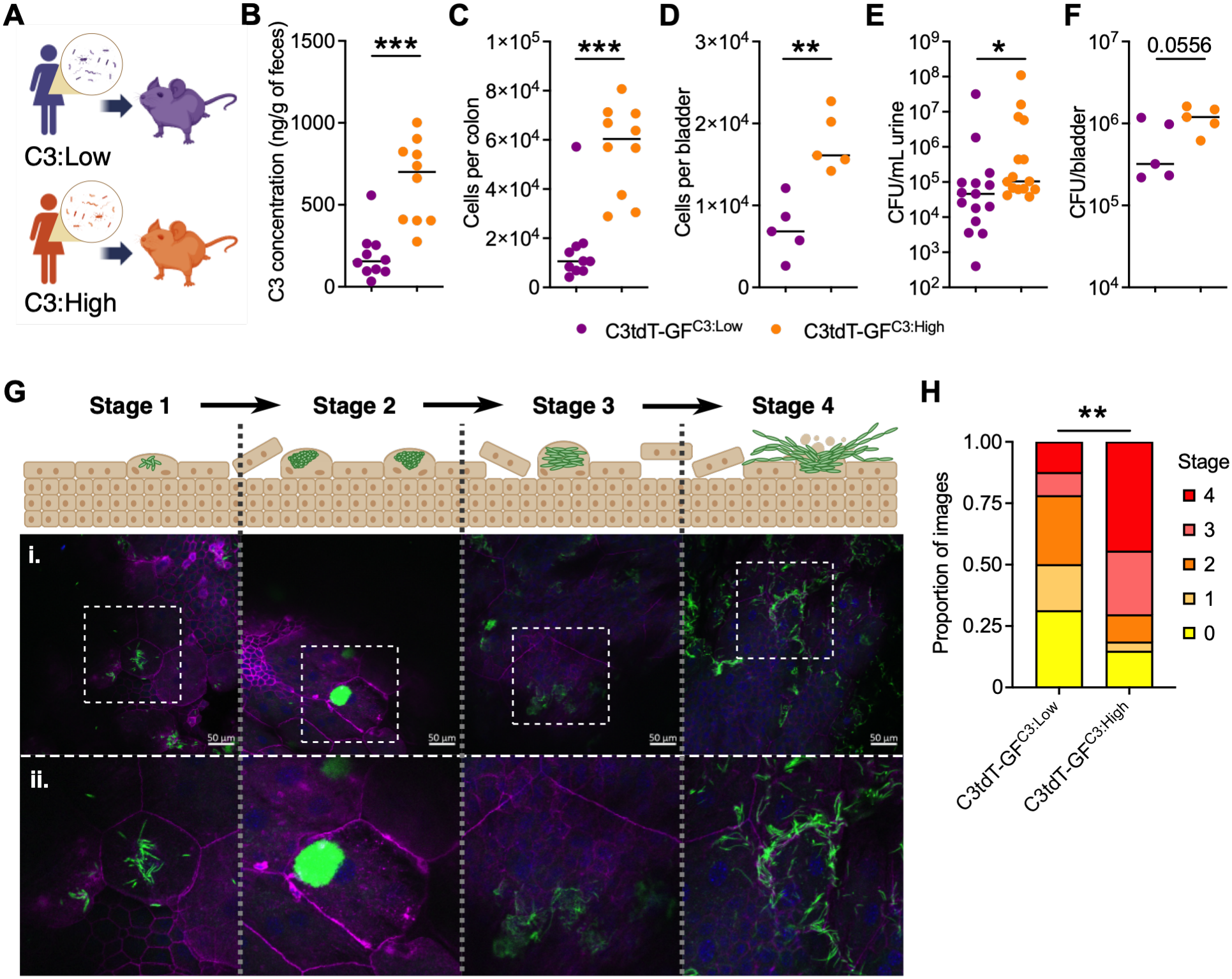
Human microbiota colonization alters bladder C3 levels and susceptibility to UPEC infection. **(A)** Experimental scheme: Germ-free C3 reporter mice (C3tdT-GF) were colonized with human fecal microbiota stratified by donor fecal C3 levels. **(B)** Fecal C3 levels in C3tdt-GF^C3:Low^ and C3tdt-GF^C3:High^ animals. **(C-D)** Quantification of C3^+^ epithelial cells in the **(C)** colon and **(D)** bladder at 21 days post-colonization. **(E-F)** Bacterial titers in **(E)** urine and **(F)** bladder tissue at 6 hpi. **(G)** Schematic of IBC stages with representative images from splayed bladders of C3tdt-GF^C3:Low^ and C3tdt-GF^C3:High^ mice. **(i)** Representative single z-frames; additional z-frames shown in fig. S10). **(ii)** zoomed in views highlighting characteristic IBC features. Pseudo-coloring: UTI89:GFP; green, DNA; blue, F-actin; purple. **(H)** Blinded quantification of IBC stages from bladder images, reported as the proportion of images per group. Statistical analyses: **A-F**; Mann-Whitney U-test, **G**; Fisher’s exact test. P-values: *; <0.05, **; <0.01, ***; <0.001.

Recipient mice recapitulated donor phenotypes. After transplantation, C3tdt-GF^C3:High^ mice exhibited more than threefold higher fecal C3 levels than C3tdt-GF^C3:Low^ mice (Fig. 4B) and increased numbers of C3^+^ intestinal cells (Fig. 4C), consistent with our previous findings (*17*). Flow cytometry analysis demonstrated that this difference extended to the bladder, where C3tdt-GF^C3:High^ mice harbored increased numbers of C3^+^ epithelial cells in the bladder under mock-infected conditions (Fig. 4D). These findings demonstrate that distinct human microbiotas can modulate baseline complement C3 levels at distal mucosal sites.

Upon transurethral challenge with GFP-expressing UTI89, C3tdt-GF^C3:High^ mice showed a >10-fold increase in urine bacterial burdens at 6 hpi, compared to C3tdt-GF^C3:Low^ mice (Fig. 4E), with a trend toward increased bladder bacterial loads (Fig. 4F). Confocal microscopy further revealed accelerated intracellular bacterial community (IBC) maturation in the C3tdt-GF^C3:High^ group. IBC development and UPEC pathogenesis was scored according to established morphological criteria in Justice et al. 2004 (*24*), ranging from no evidence of infection (stage 0), early-stage invasion (stage 1), middle-stage IBC formation (stage 2), late-stage intracellular filamentation (stage 3), and extracellular filamentation (stage 4) (Fig. 4G). Blinded analysis of whole-mount confocal z-stack images across surface bladder regions demonstrated that for C3tdt-GF^C3:High^ mice ∼75% of bladder regions imaged aligned to stage 3-4 pathology. In contrast, ∼75% of infected regions imaged from C3tdt-GF^C3:Low^ were graded as stage 0, 1 or 2 (Fig. 4H), consistent with accelerated IBC maturation in mice colonized with high-C3 donor microbiota.

Flow cytometric analysis of pooled urine samples (2-3 mice a pool) from infected C3tdt-GF^C3:High^ and C3tdt-GF^C3:Low^ supported enhanced epithelial disruption. All samples contained CD45^+^ leukocytes in urine, however, several C3tdt-GF^C3:High^ urine pools contained markedly higher numbers of EpCAM^+^ epithelial cells compared to C3tdt-GF^C3:Low^ mice (fig. S9). Two of four C3tdt-GF^C3:High^ pools contained >300 epithelial cells (∼16% of total recovered cells). Among pools containing many exfoliated epithelial cells in urine, 85-95% of the epithelial cells were C3^+^, indicating enrichment of C3-expressing cells among shed epithelia. Collectively, these data demonstrate that human gut microbiota with high C3-inducing capacity elevate baseline bladder C3 levels and enhance epithelial susceptibility to UPEC invasion, promoting increased bacterial burden, accelerated IBC formation, and exacerbated epithelial exfoliation.

## Discussion

Our findings establish the GIT microbiota as a regulator of bladder epithelial immune response that alters susceptibility to UTI. Using gnotobiotic models, single-cell transcriptomics, spatial imaging, and functional invasion assays, we demonstrate that GIT microbial communities establish baseline complement programs in the bladder prior to pathogen exposure. These findings redefine early UTI not simply as a consequence of pathogen virulence and acute host response, but as an outcome conditioned by preexisting, microbiota-encoded epithelial immune states.

Complement C3 emerged as a central node linking microbiota composition to UTI susceptibility, with GIT-colonized mice exhibiting elevated baseline C3 expression. Notably, this microbiota-driven complement program, typically associated with host defense, was exploited by UPEC to enhance epithelial invasion. In organoid systems, C3 opsonization promoted bacterial entry and intracellular community formation, indicating that complement can establish a permissive epithelial environment for infection. Thus, rather than functioning solely as a protective effector, epithelial C3 represents a determinant of susceptibility that can be exploited by pathogens during the earliest stages of infection, consistent with prior observations in kidney proximal tubular epithelial cells (*19–22*).

Critically, this mechanism extends to human microbial variation. Transplantation of human fecal microbiotas stratified by C3-inducing capacity transferred predictable differences in both gastrointestinal and bladder C3 expression to GF recipients. High-C3-inducing communities conferred increased bacteriuria, accelerated IBC maturation, and amplified epithelial injury upon UPEC bladder infection. These findings demonstrate that inter-individual variation in gut microbiota composition encodes distinct complement-dependent bladder immune states that directly influence infection trajectory.

Together, these results support a model in which the gut microbiota calibrates epithelial immune programs at distal mucosal sites prior to pathogen exposure, thereby shifting the balance between protective and pathological host responses. Our data indicate that baseline complement C3 levels represent a critical early determinant of this balance. Elevated C3 establishes a permissive environment for UPEC entry during the initial hours of infection, accelerating IBC formation and amplifying downstream inflammatory cascades. This framework aligns with prior observations that modulation of inflammatory and immune responses influences UTI severity. Partial neutrophil depletion and COX-2 inhibition mitigate chronic cystitis in susceptible models, whereas complete neutrophil ablation worsens outcomes (*25*). These studies, together with our findings, suggest that infection outcome is governed not simply by immune magnitude, but by the timing and baseline calibration of epithelial and innate immune programs. Microbiota-dependent complement induction may represent one route by which otherwise self-limited infection is pushed toward epithelial wounding, persistence, and increased susceptibility to recurrence.

Our results also provide a mechanistic framework for understanding GIT dysbiosis in recurrent UTI (rUTI). Longitudinal studies have shown that women with rUTI harbor gut microbial communities characterized by reduced diversity and depletion of butyrate-producing taxa (*7*). If the gut microbiota establishes immune set points at distal mucosal surfaces, variation in community composition could influence bladder susceptibility through multiple convergent pathways. While our study identifies complement C3 as a dominant mediator of this gut-bladder axis, additional microbiota-derived signals—including short-chain fatty acids, tryptophan metabolites, and other immunomodulatory products—may act in parallel to tune epithelial responsiveness.

In summary, we define a microbiota-dependent gut-bladder axis that governs early UTI severity by establishing epithelial complement set points prior to infection. More broadly, these findings extend the concept of mucosal immune conditioning by demonstrating that intestinal microbial communities regulate immune programs at anatomically distant organs. Importantly, these programs can be subverted by pathogens such as UPEC to promote invasion and persistence, highlighting a fundamental principle: commensal microbes establish tissue-specific thresholds that determine whether early inflammatory responses are protective or permissive. Deciphering how microbial communities calibrate these thresholds, and how pathogens exploit them, may provide new strategies to modulate host susceptibility across infectious and inflammatory diseases.

## Acknowledgements

We thank the supportive staff at the WashU Gnotobiotic Research, Education and Transgenic core (development supported by National Institutes of Health C06OD028306) for support of and assistance with gnotobiotic experiments. We thank Denise Sanick and Suzanne Hickerson for their immense help in animal experiments, sample collection, organoid culturing, and more. We thank Nathaniel C. Gualberto for all experimental and laboratory assistance including cloning expertise. We thank Wandy Beatty and the Microbiology Imaging Facility in the department of Molecular Microbiology as Washington University in St. Louis for their education and expertise.

## Funding

National Institutes of Health R01DK121822 (SJH and AME)

National Institutes of Health R01DK132327 (SJH)

National Institutes of Health New Innovator Award 1DP2AI184835-01 (MW)

National Institutes of Health R01AI165915 (ALK)

National Institutes of Health U01AI163964 (GJR)

National Institutes of Health T32GM007067 and T32GM139774 (BSO)

Doris Duke Charitable Foundation (2019083) (ALK)

Washington University in St. Louis start-up funds (MW)

## Author Contributions

Conceptualization: BSO, ALK, AME, MW, SJH Formal Analysis: BSO, XQ

Funding Acquisition: BSO, GJR, ALK, AME, MW, SJH Investigation: BSO, XQ, YP, LZ, XT

Methodology: BSO, SKR, HLS, TJH, XW, ALK

Validation: BSO, XQ, YP, DP Visualization: BSO, DI

Supervision: JPA, JW, GJR, MW, SJH Writing – Original draft: BSO

Writing – Review and editing: BSO, XT, SKR, KWD, HLS, GJR, ALK, AME, MW, SJH

## Data and materials availability

All supporting summary statistics are included in the figures, tables, and supplemental materials. Data repository is available at Bioproject: PRJNA1463278.

## Supplementary Materials

Materials and Methods Figs. S1 to S11

Tables S1 to S2

References (26–45)

Movies S1 to S2

Data S1 to S3

## Supplementary Materials for

## Materials and Methods

### Bacterial strains and culturing

The bacterial strains used in this study were derivatives of the human *E. coli* cystitis isolate UTI89 (table S1). For *in vivo* and *in vitro* experiments UTI89 was cultured in type 1 pili expressing conditions: A single colony was grown statically in liquid LB media at 37°C for 24-hours before sub-culturing 1:1000 into fresh media and statically cultured at 37°C for 18-hours. GFP plasmid strains were cultured in antibiotic selection LB media.

### Mouse strains

All mice used in this study were female. Conventional specific pathogen-free C57BL/6 mice were obtained from Charles River Laboratories. Germ-free C57BL/6 mice were obtained from the Washington University Gnotobiotic Core (WU-GREaT). C3 reporter mice (C3^IRES-tdTomato^ C57BL/6) (*18*) were rederived in GF conditions via *in vitro* fertilization and embryo transplant into GF recipients with the assistance of the WU-GREaT.

### Gnotobiotic husbandry and microbiota transplantation

Germ-free mice were bred and maintained in a flexible film isolator (Class Biologically Clean). Microbiome monitoring occurred bi-weekly, alternating between culture (Charles River LTM) and 16S shotgun PCR (Transnetyx) to confirm continued germ-free status. Mice are transferred from the production isolator to cages on a Sentry Rack system (Allentown) for experimental manipulations. Fecal pellets are collected prior to initiation of the experiment to confirm germfree status. The sentry cages are utilized in a certified biosafety cabinet after standard decontamination process, and the mice undergo oral gavage to colonize.

The cecal content microbiota was prepared from Charles River Laboratories SPF C57BL/6 mice by homogenizing 10mg/ml cecal contents in PBS glycerol solution under anaerobic conditions before storing aliquots in airtight HPLC vials at -80°C. The human microbiotas were prepared by homogenizing 100mg/ml human fecal samples in PBS glycerol under anaerobic conditions. At 6-8 weeks of age, animals–if not already presently on the diet–were placed on an autoclavable mouse breeder diet (LabDiet 5021) and colonized by oral gavage with 200µl microbiota. Animals were then given 3-weeks for the microbiota to engraft and stabilize prior to removal from gnotobiotic housing for experimentation.

The quantity of the original C57BL/6 SPF microbiota stock was limited part way through the study. To remedy this, we “amplified” the microbiota by colonizing GF C57BL/6 mice via oral gavage. To ensure capture of lower abundance taxa we repeated with a second colonization two-days after the first. After 3-weeks we collected cecal contents and formed glycerol stocks under anaerobic conditions as described above. The second version of the SPF microbiota was similar to the first (fig. S1, data S1) and GF^SPF^ animals had identical UTI susceptibility phenotypes between the two microbiota versions.

### Mouse Bladder Infections and Pathogen Burden Quantification

Transurethral catheterization was performed to slowly deliver 10^7^ CFU UPEC in 50 µl into the bladder of mice. Mock bladder infections were performed identically with the delivery of sterile PBS. Post-infection, urine, bladder, and kidneys were collected and utilized to determine bacterial burden. Bladders and kidneys were homogenized in 1ml sterile PBS and these tissues, as well as post-infection urine, were serially diluted and plated on antibiotic selection plates to quantify bacterial colony forming unit titer.

### Fluorescent Microscopy: IBC and exfoliation characterization

For bladder fluorescent microscopy infected bladders were dissected, midsagittally sliced, and then stretched and pinned so the lumen of the bladders faced upwards. Bladders were then fixed with 4% PFA before staining. For IBC imaging and quantification bladders were stained with DAPI and Phalloidin Alexa Fluor 633 (Invitrogen). UPEC visualization was via GFP fluorescence. IBC enumeration and representative imaging was performed with a Zeiss LSM880 laser scanning confocal microscope (Carl Zeiss Inc. Thornwood, NY). The system is equipped with 405nm diode, 488nm Argon, 543nm HeNe, and 633nm HeNe lasers. Plan-Apochromat 20X (NA 0.8) and C-Apochromat 40X water immersion (NA 1.2) objectives were used. ZEN black software (version 2.1 SP3) was used for multichannel image acquisition and for obtaining Z stacks through the depth of the tissue sections. For absolute counts IBCs were blindly scored through the eye-piece objectives while z-stack representative images were captured and analyzed with ZEN software. For scoring IBC infectious stage, 12 representative z-stack images of each bladder were blindly imaged (5 bladders per group). These images were then blindly scored by another researcher for the stage the entire image region most closely aligned on a 0-4 scale adapted from Justice et al. 2004 (*24*); 0: few to no internalized bacteria, 1: early-stage invasion IBC formation, 2: middle-stage IBC formation, 3: late-stage IBC beginning internal filamentation, 4: extracellular filamentation. For scoring exfoliated regions numerous 20X bladder z-stack images were blindly captured over representative regions. In ZEN black software these images were then blindly processed by tracing exfoliated regions to calculate area of exfoliation from entire image area.

### Fluorescent Microscopy: Three-dimensional complement C3 imaging

C3 fluorescent biogeography imaging was performed with a modified protocol of the previously published ADAPT-3D method (*26*). Bladders were midsagittally sliced and fixed in 4% PFA, overnight at 4°C. Following fixation, tissues were washed three times in 1×PBS + 10U/mL heparin and then incubated in ADAPT:DC at room temperature, on an orbital shaker, overnight until partial transparency was achieved. Tissues were then washed three times in 1×PBS + 10U/mL heparin and incubated overnight in ADAPT:BS (blocking solution) with gentle shaking. For detecting C3-tdtomato, the tissues were then incubated with a rabbit polyclonal antibody against RFP (Rockland, Cat# 600-401-379) dissolved in ADAPT:BS (1:500) at room temperature for 48 hours on an orbital shaker. Tissues were then washed in 1×PBS + 10U/mL heparin + 0.2% Tween-20 followed by incubation with DAPI and a secondary antibody against RFP (Donkey anti-Rabbit AF555, Invitrogen, Cat# A32794) dissolved in ADAPT:BS (1:300) for 48 hours. Tissues were then washed thoroughly with 1×PBS + 10U/mL heparin + 0.2% Tween-20 and incubated with an anti-Rabbit Fab fragment antibody (Jackson ImmunoResearch, Cat# 111-007-008) to block any exposed rabbit Fc regions from prior antibodies. Tissues were then incubated with AF488-conjugated anti-GFP antibody (Invitrogen, Cat# A21311) dissolved in ADAPT:BS (1:500) overnight. After immunostaining, tissues were refractive index matched by incubating with ADAPT:RI until they were optically transparent. The cleared tissues were imaged with an inverted Leica SP8 microscope and images were analyzed and processed with Imaris software (Oxford Instruments).

### Analytical flow cytometry

For urothelial cell capture, mouse bladders were dissected and incubated in an EDTA stripping solution before manual scraping of the urothelium to collect uroepithelial cells. Uroepithelial cells were then incubated in a 0.25% trypsin-EDTA solution for single cell suspension. For immune cell and stromal cell capture, after scraping off urothelial cells the remaining bladder tissue was finely diced before incubating in Liberase TM as previously described (*27*). Cells from both treatments were then pooled together for each bladder through a 100µm filter before staining. Conjugated fluorescent antibodies can be found in table S2.

Analytical flow cytometry was performed on a four-laser CYTEK Aurora (CYTEK Biosciences). Spectral unmixing was performed with CYTEK’s SpectroFlo software. CountBright absolute counting beads (Invitrogen) were used as designed to calculate absolute cell quantities. Flow cytometry results were analyzed using FlowJo^TM^ software (BD Life Sciences).

### Mouse fecal DNA extraction and V4-16S rDNA sequencing and analysis

V4-16S rDNA sequencing of mouse fecal and cecal samples for colonization efficiency and taxonomic analysis were performed as previously described (*28*). Briefly, fecal and cecal samples were homogenized in a phenol:chloroform:isoamyl alcohol extraction buffer by bead beating. The crude DNA aqueous layer of was isolated and purified using the 96-well Qiaquick PCR clean-up kit (QIAGEN #28183). The V4 region was PCR amplified using barcoded 515F and 806R primers (*29*) with a high-fidelity DNA polymerase (Invitrogen, #11304011). Barcoded, amplified genomic DNA was sequenced using using an Illumina MiSeq with 2×250bp chemistry. FastQ files representing V4 16S rDNA sequencing were demultiplexed and then trimmed and binned into ASVs using DADA2 (*30*). Taxonomic classification was conducted using a Silva taxonomy database version 138.1 (*31*) with dada2. Taxonomic tree was generated with QIIME2 (*32*). Alpha and Beta diversity analyses were performed with Phyloseq (*33*). A taxonomic list can be found in supplemental data (data S1).

### Primary urothelial stem cell culturing and differentiation

Primary urothelial stem cells were isolated and cultured similarly to as previously described by Russell et al. 2023 (*23*). Bladder tissue from specific-pathogen free Charles River C57Bl/6 mice was bisected and incubated in stripping solution at 4°C overnight. Urothelial cells were then scraped off the tissue and resuspended in collagenase IV solution at 37°C for 20 minutes prior to disaggregation by pipetting and filtering through a 100µm strainer. The cells were cultured in 3D Matrigel cultures with 50% L-WRN conditioned media containing 10mM Y-s7632 and 10mM SB431542 (R&D System). Cells were passaged and split (1:2-3 wells) every 3-4 days. Urothelial stem cells were passaged a minimum of 10 times prior to experimentation to ensure removal of non-stem cells. For passaging, urothelial stem cells were resuspended and scratched off plates in 500µl 0.5mM PBS-EDTA, combined, pelleted in 500µl and then added 500µl TrypLE Express Enzyme 1X (Gibco cat 12604013) and incubated in a 37°C water bath for 6 minutes. Cells were then dissociated through vigorous pipetting before quenching with washing media (10% v/v FBS in DMEM/F12 with HEPES and 2mM L-glutamine). For differentiation, cells were filtered through a 40µm cell strainer before plating on Matrigel (Corning, Cat No: CB 40234) coated transwell insert plates (Costar ref: 3470) at a density of 2*10^5^ cells/well and grown for 24-hours in 50% conditioned media with inhibitors. 50% conditioned media was then switched to 5% conditioned media in reduced serum Advanced DMEM media (Gibco ref 12634). Media was changed every 3-days and trans-epithelial electrical resistance (TEER) was measured to determine differentiation state. Wells with cells reaching a maximum TEER reading >4,000 ohm * cm^2 were considered differentiated.

### *In vitro* primary urothelial cell infection assays

6-hour *in vitro* gentamicin protection assays were performed by growing UTI89 under static type 1 pili inducing conditions prior to concentrating cells and resuspending to an MOI ∼50 in 10% mouse serum in Advanced DMEM media (Gibco, #12634). ΔhlyA mutants (table S1) were used for these experiments as the presence of alpha-hemolysin in WT UTI89 greatly reduced the recovery potential post-gentamicin treatment. Mouse serum from WT and C3-/- animals was collected fresh day of experiment. Bacteria cultures were incubated in serum containing media for 10 minutes prior to replacing the apical side media of the transwell cultures and centrifuging at ∼350rcf for 10 minutes to encourage bacteria contact with the urothelial cell layer. After spinning, infected cells were transferred to cell culture incubators for 30 minutes to allow invasion after which infection media was removed and replaced with reduced serum Advanced DMEM (Gibco, #12634) containing 100ug/ml gentamicin for 1.5 hours to kill extracellular bacteria. After gentamicin treatment media was removed, cells were washed, reduced serum media was replaced, and the cells were incubated for approximately 4 more hours for a total 6-hour infection. To enumerate CFUs the permeable polyester membranes were excised and homogenized in 1ml sterile PBS before serial dilution and plating on antibiotic selection plates.

Confocal microscopy of infected urothelial primary cells was performed on a Zeiss LSM880 laser scanning microscope similarly as described above. Adaptations included utilizing UTI89+pcomGFP. After 30 minutes of invasion reduced serum with gentamicin was added for an additional 8 hours of infection to kill any extracellular bacteria. Cells were washed then then fixed with 4% PFA prior to staining with DAPI and Phalloidin Alexa Fluor 633 (ThermoFisher Scientific, #A22284). Fixed polyester membranes were then excised and whole mounted on slides for confocal microscopy. Enumeration of IBC-like colonies were counted through microscope eye-piece objectives in a blinded manner. Z-stack images were obtained and analyzed with the ZEN black software.

### Single-cell RNA-seq Tissue processing and 10X genomics

Eight gnotobiotic animals were split into four experimental groups and infected as previously described. After dissection, bladder digestion and single cell suspension for uroepithelial single-cell RNA-sequencing was performed as described for analytical flow cytometry above. Replicate bladders were pooled together before staining cells with a dual barcoding approach. In our first round of tagging we utilized TotalSeq^TM^-B030x anti-mouse antibody (BioLegend) as recommended by the manufacture; one barcode per experimental group. To ensure uroepithelial cell capture we also included an anti-EpCAM-Biotin tethered antibody. The second round of staining utilized TotalSeq^TM^-B095x-PE-strep (BioLegend) to barcode and fluorescently label epithelial cells. After barcoding, experimental groups were pooled and DAPI was utilized as a viability marker. Fluorescence activated cell sorting was performed on a BD FACSAria^TM^ III Cell Sorter (BD Biosciences) and collected 60,000 cells total for sequencing. 10X Genomics 3’ V4 - GEM-X was performed by the Genome Technology Access Center at the McDonnell Genome Institute at Washington University in St. Louis.

### Single-cell RNA-seq processing and analysis

Sequencing reads were processed with Cell Ranger Single-Cell Software (v8.0.0, 10x Genomics) to align reads to the GRCm38 mouse reference genome (vM23) and generate UMI count matrices. From a raw matrix of 16,895 cells, downstream analysis was performed using the Seurat R package (v5.2.1). Quality control (QC) was applied to filter cells based on the following criteria: total UMI counts < 10,000, detected genes < 4,000, mitochondrial gene fraction > 5%, ribosomal gene fraction > 30%, or a log10 (GenesPerUMI) score < 0.8. Genes detected in fewer than 3 cells were also excluded. The data were then normalized using NormalizeData with the LogNormalize method, and the top 2,000 highly variable genes were identified with FindVariableFeatures. Technical confounders, including total UMI counts and mitochondrial percentage, were regressed out during scaling with ScaleData. Principal component analysis (RunPCA) was performed on the scaled data, and the top 40 PCs were used for downstream analysis. A shared nearest-neighbor graph was constructed (FindNeighbors), and clusters were identified (FindClusters). UMAP (RunUMAP) was used for visualization of epithelial cell subset (n = 10,316) and revealed six distinct epithelial subtypes. Differential expression analysis was performed using Seurat’s FindAllMarkers function with the default Wilcoxon Rank Sum test. The density of gene expression on UMAP embeddings was visualized using the plot_density function from the R package Nebulosa (v1.12.1). Gene set enrichment analysis was performed using MSigDB GSEA v4.3.3 (*34–36*) using the Preranked function. Input data was preranked markers exported from cluster comparisons with Seurat’s FindAllMarkers function. The MSigDB gene set used for analysis was v2025.1.Mm.symbols.gmt.

### Analysis of published single-cell data

For the gene expression profiles of complement system genes in human bladder cells, processed scRNA-seq data from the Tabula Sapiens atlas (*16*) were downloaded from the Gene Expression Omnibus under accession GSE201333 in AnnData format. The AnnData object was converted to a Seurat object using sceasy (R v4.3.1; Seurat v5.2.1; sceasy v0.0.7; reticulate v1.38.0). Cells were selected if their original metadata indicated the bladder as the organ of origin (annotation: “Bladder”) and 10x Genomics as the profiling platform. According to the metadata provided by the original study, the selected bladder cells were derived from three donors with no reported bladder-related disease. A total of 23,422 bladder cells were analyzed, comprising endothelial cells (n = 342), epithelial cells (n = 3,924), immune cells (n = 10,742), and stromal cells (n = 8,414). The count matrix was normalized with Seurat NormalizeData using the LogNormalize method with a scale factor of 10,000. Gene expression patterns were visualized using the Seurat functions VlnPlot and DotPlot.

### Human subjects

The human fecal samples were obtained from the UroPathogen Suveillance (UPS) study, which was designed to investigate the contribution of the human commensal microbiota on recurrent UTI. An adult population (ages 18 to 49 years) were recruited from the St. Louis, Missouri area. Inclusion criteria for the recurrent UTI cohort included a history of recurrent UTI; meaning 3 or more UTIs in the previous year. Enrollment for the healthy cohort included one or fewer UTIs in their lifetime. Exclusion criteria for both groups included: (1) vesicoureteral reflux, (2) ureteropelvic junction obstructions, (3) other conditions that result in abnormal urodynamics, (4) current pregnancy or planned pregnancy during the study, (5) history of interstitial cystitis, (6) history of immunosuppression via medical condition or pharmacologic intervention, (7) uncontrolled type 1 or type 2 diabetes (HA1C ≥ 7), and (8) diagnosis with Crohn’s or Ulcerative Colitis. All samples described in this study were obtained during the enrollment visit when subjects were not experiencing an active infection. Written informed consent was obtained from all patients, and the protocol was approved by the Washington University Institutional Review Board (IRB ID# 201809157, IRB Title: WU 323 rUTI in women).

### UPS stool DNA extraction, library preparation, and sequencing

Total nucleic acid from human stool was extracted using the Qiagen PowerFecal Kit. Extracted DNA was quantified using a fluorescence-based PicoGreen assay. DNA libraries were constructed from extracted DNA using the Nextera XT kit (Illumina), and libraries were then sequenced on an Illumina NovaSeq 6000 instrument. in 151 bp paired-end read mode. Raw sequencing reads were processed using the Metagenomics workflow from the SeQuoia pipeline (https://github.com/broadinstitute/seQuoia), which utilizes TrimGalore (v0.6.5) (*37*), KneadData (v0.7.2) (*38*), and FastQC (v0.11.8) (*39*) to remove adapter sequences, low-quality bases, and human-derived reads. Taxonomic profiling was then performed using MetaPhlAn4 (v4.0.6) (*40*).

### Human fecal microbiota selection for transplantation

Human fecal samples for microbiota transplant were selected based on fecal complement C3 concentration, taxonomic abundance, and study cohort. Fecal C3 concentration of the study’s enrollment samples was determined by ELISA (abcam, ab108823). Taxonomic correlation to fecal C3 concentration further refined samples selected by looking for taxa correlated or anti-correlated with fecal C3 levels. Finally, donor cohort was used by selecting a high-C3 sample from the recurrent UTI donors and a low-C3 sample from the healthy donors. Using these parameters, we selected our samples: 1) A high-C3 concentration sample with high relative abundance of *Bacteroides uniformis* (SGB1836) and low relative abundance of *Eubacterium rectale* (SGB4933) from a recurrent UTI donor (fig. S11A). 2) A low-C3 concentration sample with low relative abundance of *Bacteroides uniformis* (SGB1836) and high relative abundance of *Eubacterium rectale* (SGB4933) from a healthy subject (fig. S11B). It was additionally confirmed these samples did not contain any detectable *E. coli*. These two samples were then orally transplanted into GF animals giving rise to GF^C3:high^ and GF^C3:low^ groups as described in gnotobiotic husbandry methods above.

### Figures

Figures 1A, 2E, 3A, 4A, 4F, and S10 were created in part with Biorender (Biorender.com).

**Fig. S1.**
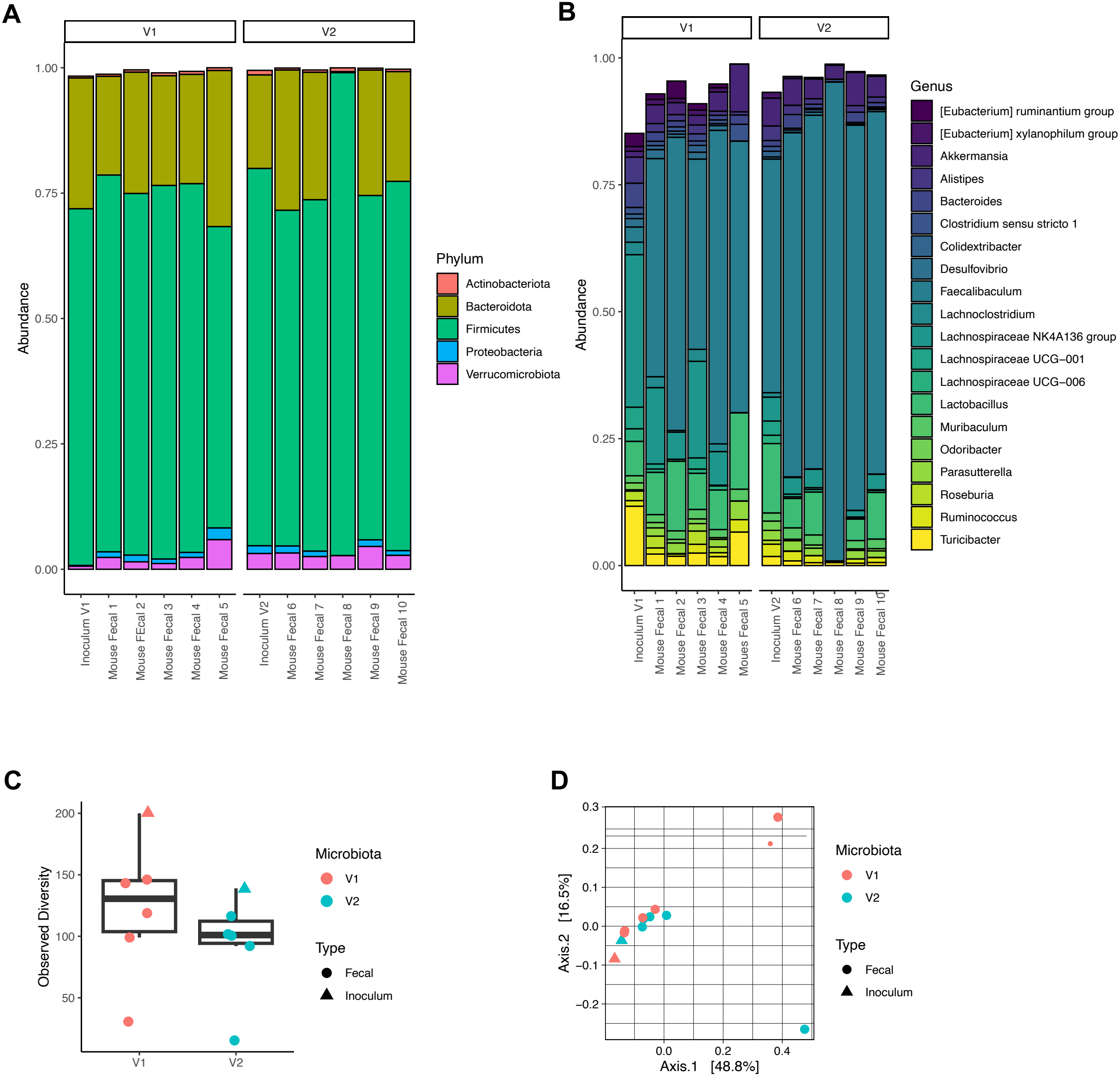
16S rRNA gene sequencing analysis of microbiota colonization. Two representative independent colonization experiments were performed using C57BL/6 microbiota inocula (Version 1 and Version 2). Fecal 16S rRNA gene sequencing confirmed similar microbial composition across inocula, consistent with reproducible bladder infection phenotypes. **(A and B) Relative abundance** of microbial taxa at the phylum and genus levels in mouse fecal samples following colonization. Overall community structure was comparable between groups. **(C) Alpha diversity** analysis showed that similar taxonomic richness across inocula. **(D) Beta diversity:** Principal coordinates analysis (PCoA) of unweighted UniFrac distances showed clustering of fecal samples with their respective inoculum.

**Fig. S2.**
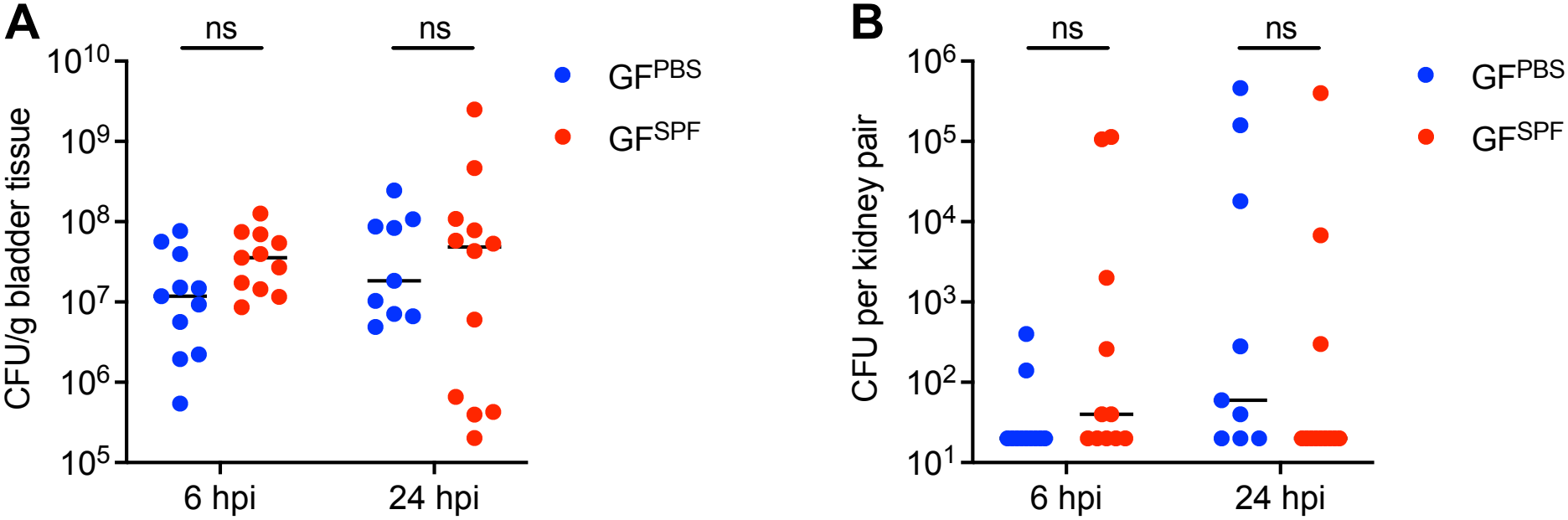
UTI89 bacterial titers in bladder and kidney tissues. **(A)** Bladder tissue titer showed a trending difference at 6hpi and no difference at 24hpi. **(B)** Kidney titers were comparable between groups at both time points. Statistics were performed using the Mann-Whitney U-test with Holm-Šídák multiple comparisons correction.

**Fig. S3.**
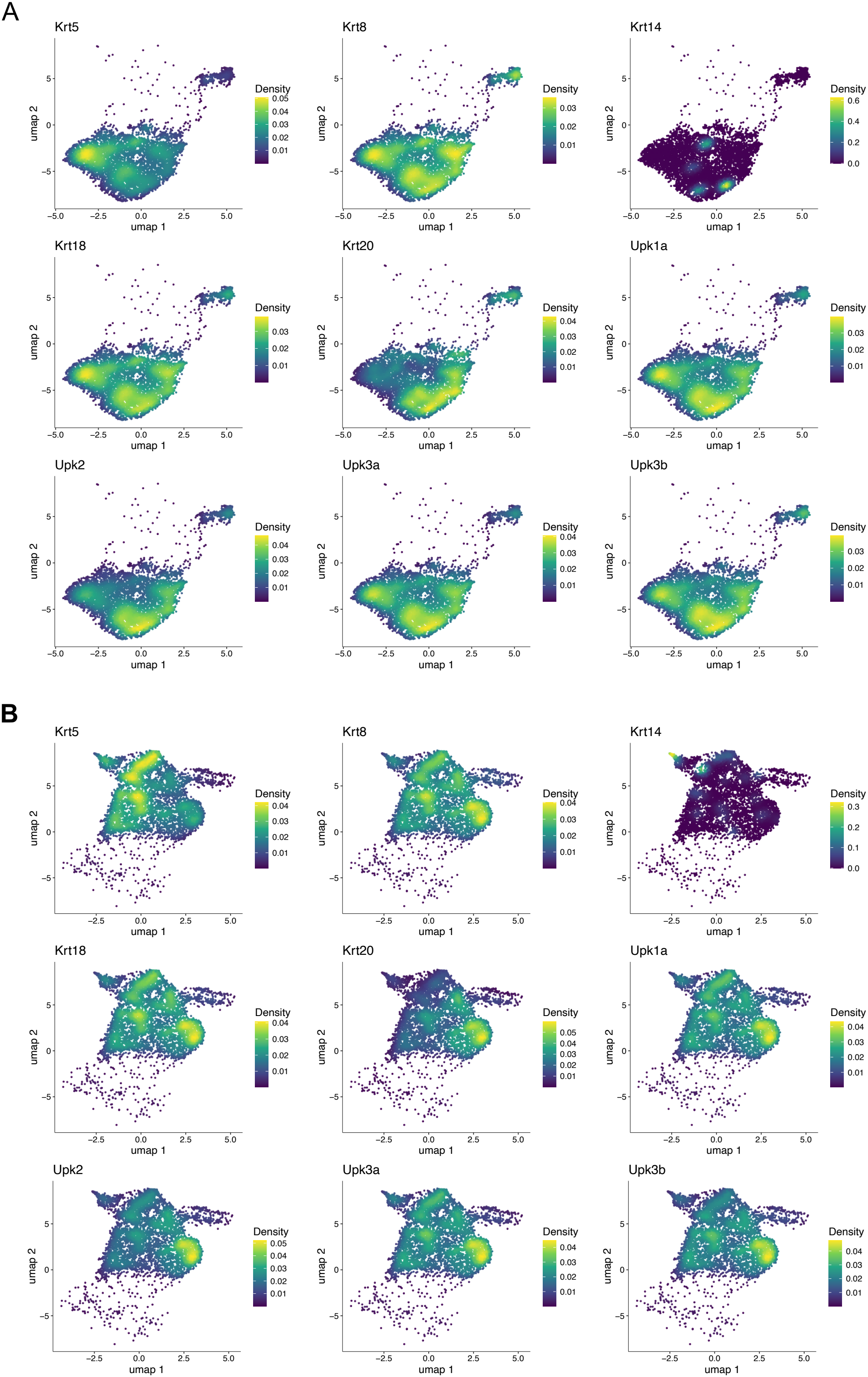
Uroepithelial cell marker expression in single-cell RNA-sequencing data, including uroplakin and cytokeratin genes. Gene expression density plots were generated using the Nebulosa package (REF). **(A)** Cells from mock (uninfected) bladder samples. **(B)** Cells from UTI89 infected bladder samples.

**Fig. S4.**
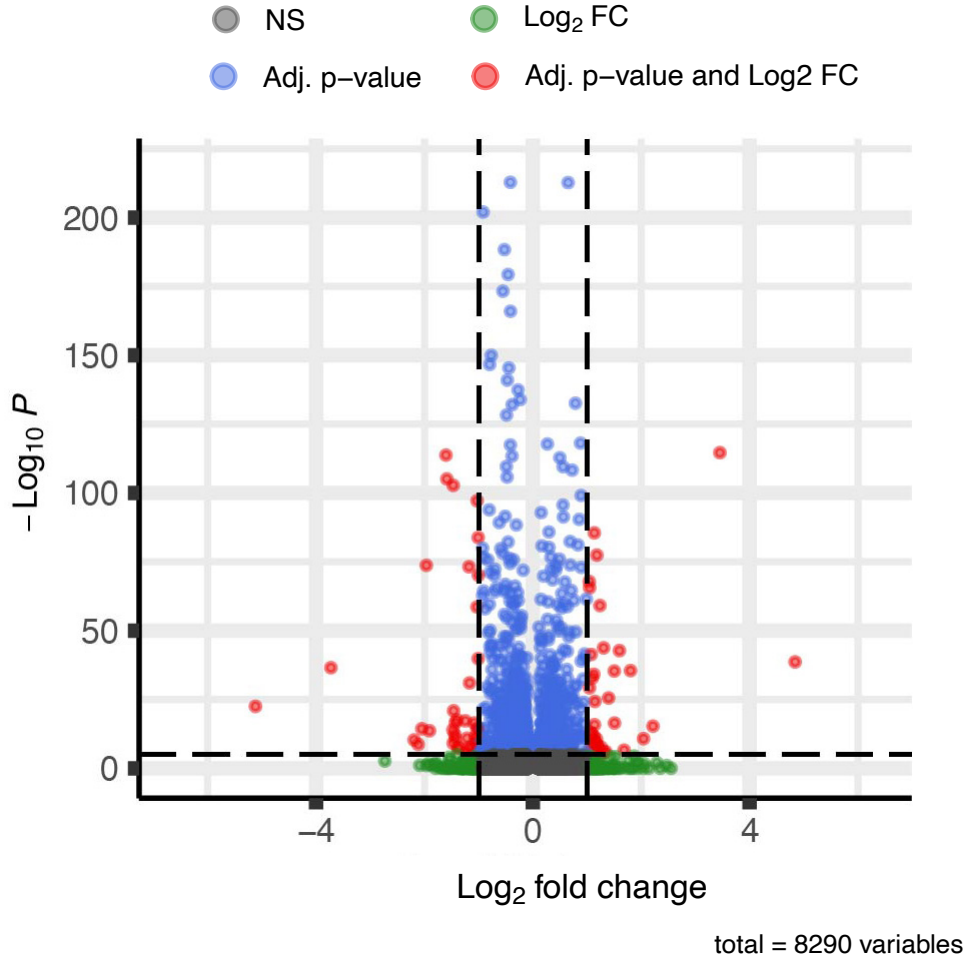
Volcano plot of differentially expressed genes in uninfected bladder epithelial cells using single-cell RNASeq data. Positive Log2 fold-change values indicate increased expression in GF^SPF^ compared to GF^PBS^.

**Fig. S5.**
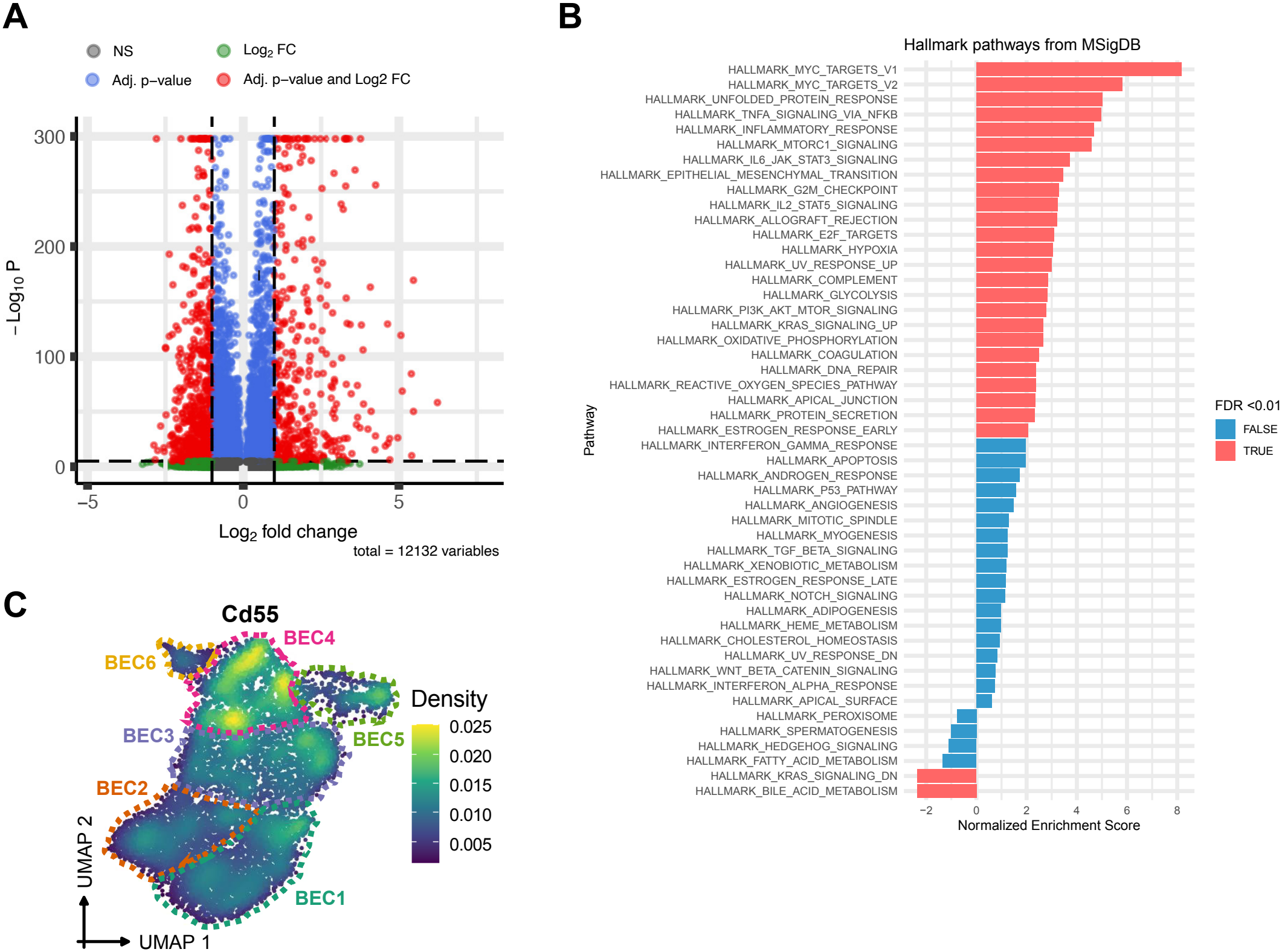
Single-cell RNA-sequencing analysis of differential expression between BEC4 and BEC3. **(A)** Volcano plot showing genes differentially expressed between BEC4 to BEC3, with positive Log2-fold change values indicating increased expression in BEC4 compared to BEC3. **(B)** Gene set enrichment analysis (GSEA) comparing BEC4 to BEC3 using the Molecular Signatures Database; positive enrichment scores indicate pathways enriched in BEC4. **(C)** UMAP feature plot of *Cd55* expression, showing enrichment in the BEC4 cluster.

**Fig. S6.**
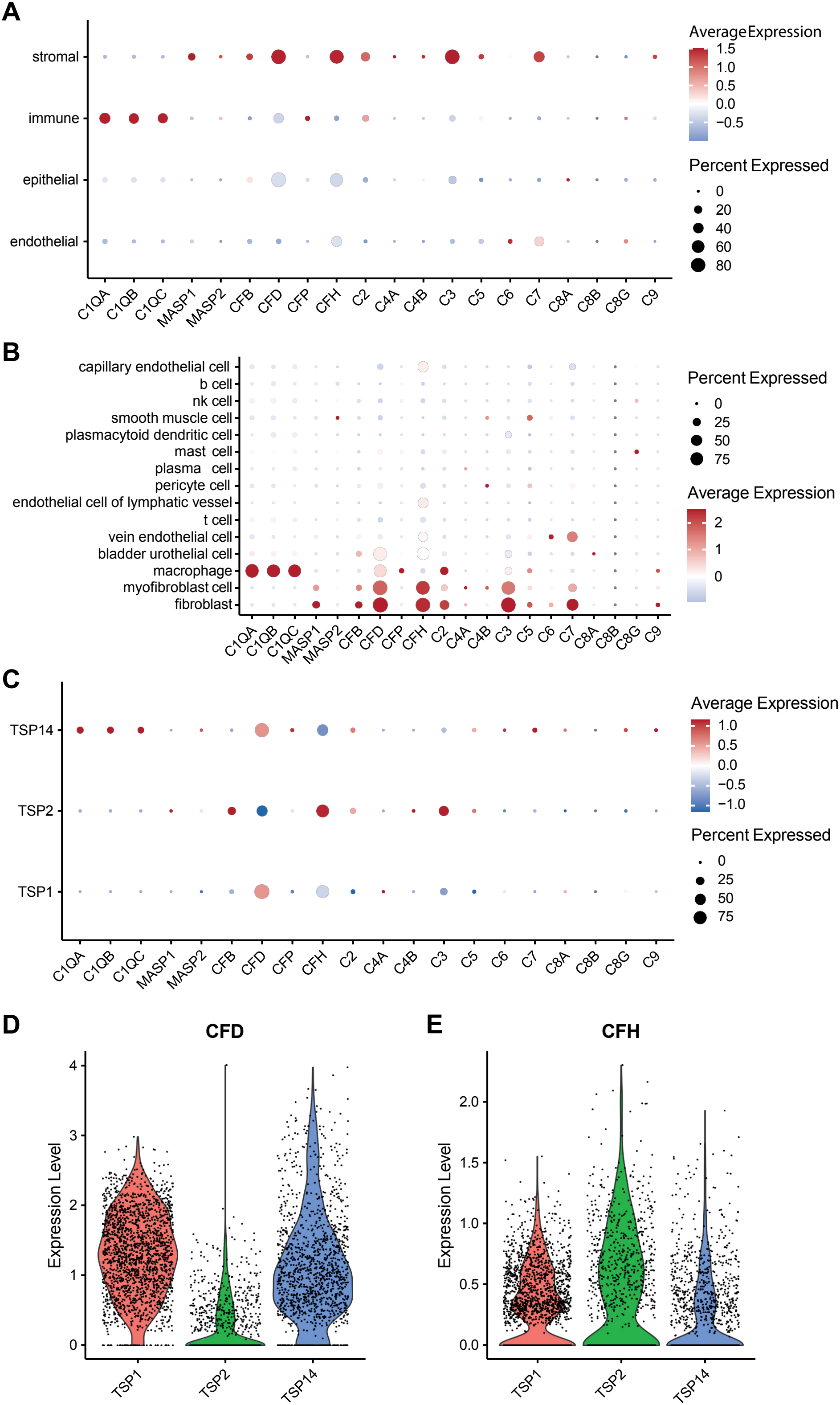
Expression of complement system genes in human bladder single-cell data from the Tabula Sapiens Consortium (REF). **(A–C)** Dot plots showing average expression levels (color) of complement genes across bladder cell populations. Dot size represents the percentage of cells within each population expressing the indicated gene. **(A)** Broad bladder cell populations. **(B)** Refined bladder cell subpopulations. **(C)** Urothelial cells across individual donors, illustrating inter-individual variation. **(D–E)** Violin plots showing expression levels of *CFD* (D) and *CFH* (E) in bladder urothelial cells across individual donors.

**Fig. S7.**
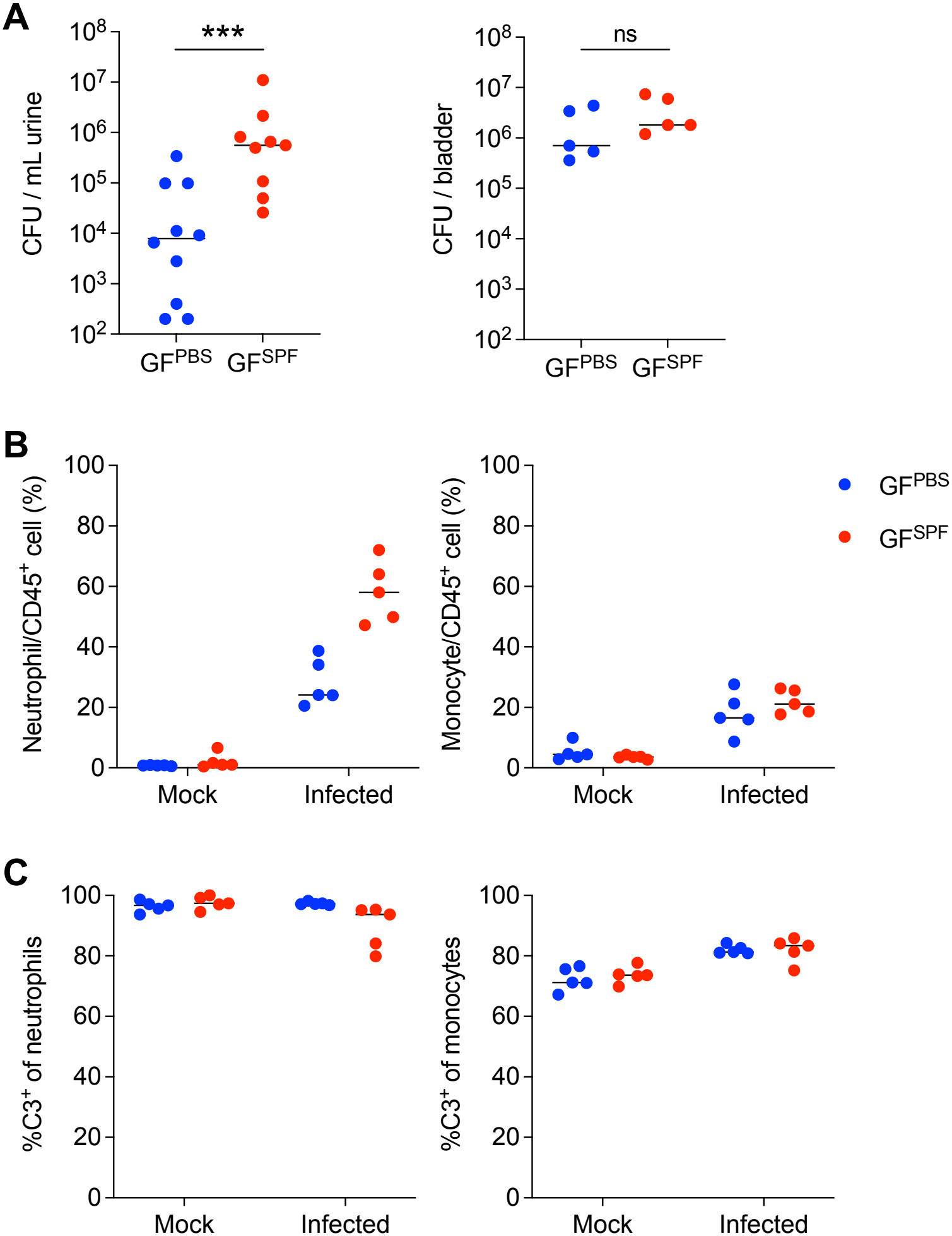
Analysis of C3tdT-GF gnotobiotic response to bladder infection. **(A)** At 6hpi, C3tdT-GF^PBS^ and C3tdT-GF^SPF^ mice exhibited responses to bladder infection consistent with GF C57BL/6 wildtype animals, including significantly higher UPEC titers in C3tdT-GF^SPF^ compared to C3tdT-GF^PBS^. **(B)** Neutrophils and monocytes as a fraction of all CD45^+^ leukocytes. **(C)** Neutrophils and monocytes are high C3-expressing (tdTomato^+^) across all experimental and infection groups. ‘Mock’ indicates trans-urethral inoculation with sterile PBS.

**Fig. S8.**
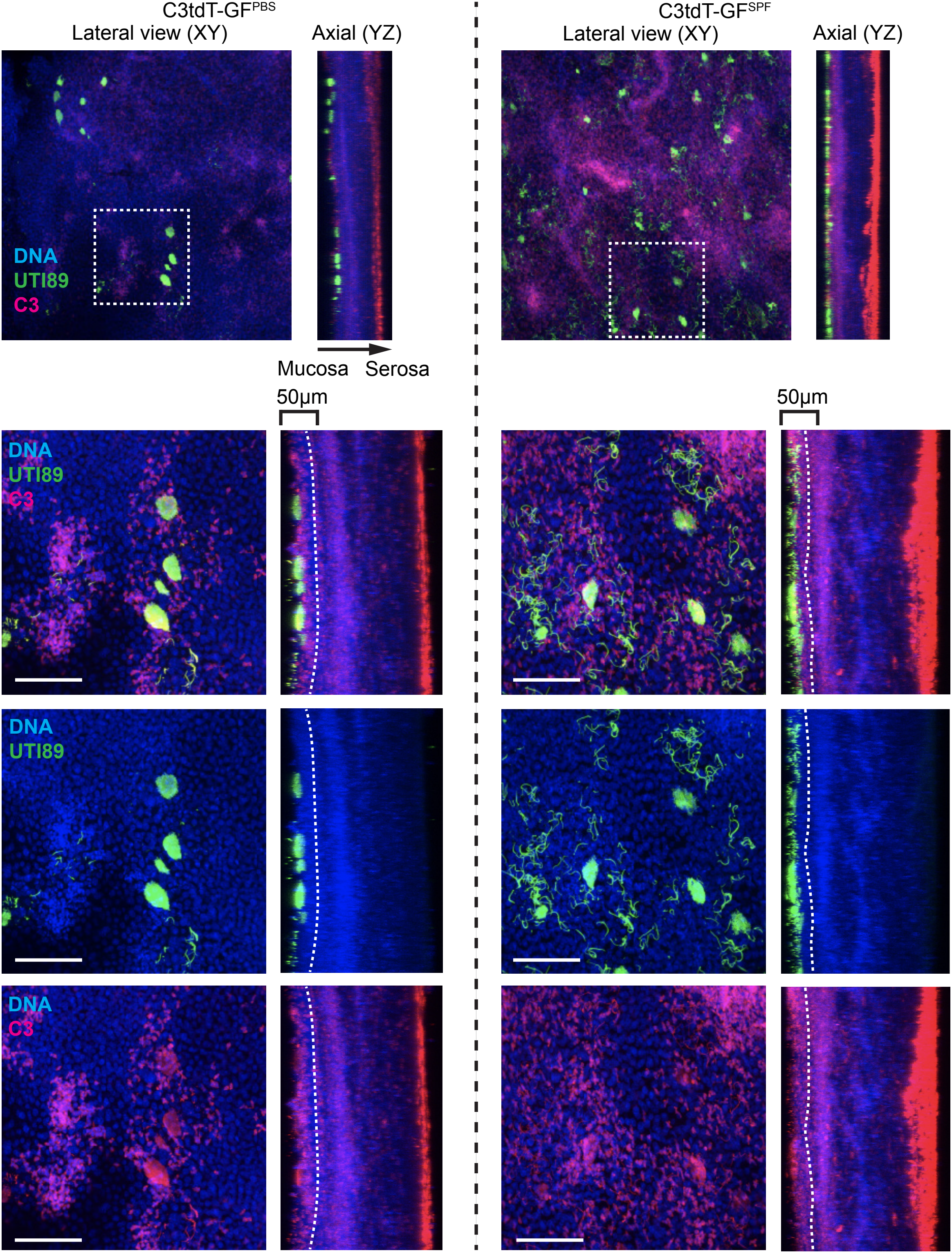
Confocal 3D imaging of C3tdT-GF models demonstrating the spatial distribution of C3 expression in the bladder. Left column: C3tdT-GF^PBS^. Right column: C3tdT-GF^SPF^. (A) 10X merged images showing the bladder surface (lateral view) and composite axial views spanning from the bladder lumen (mucosa) to the outer organ layers (serosa). (B) 25X expanded z-stack image of region identified in the 10X images. Scale bar, 100μm. Dotted line drawn in close approximation to the lamina propria. The 50μm indicator denotes the depth of the merged composite z-stack used for the 25X lateral view. Pseudocolors: Green, GFP-expressing UTI89; Red, tdTomato (C3); Blue, DAPI.

**Fig. S9.**
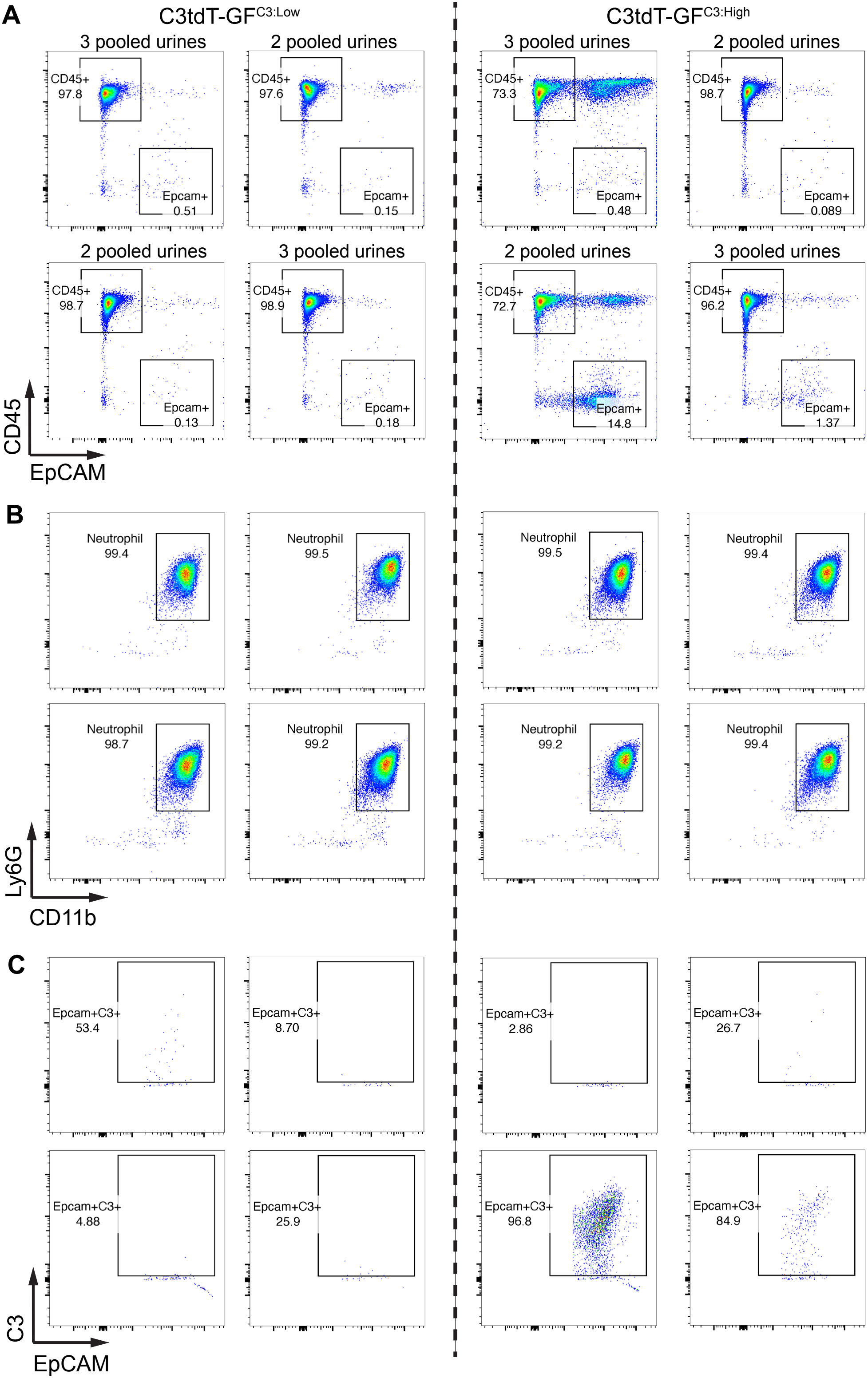
Flow cytometry analysis of pooled urine samples from the human microbiota colonization and infection experiment. Sample notation in panel A indicates the pooled urine groups analyzed across panels A-C. **(A)** Gating of leukocytes and epithelial cell populations showed that two pools from the C3tdT-GF^C3:High^ cohort exhibited a higher relative abundance of EpCAM^+^ cells compared to all other pools, consistent with exacerbated epithelial exfoliation. **(B)** Ly6G^+^ neutrophils were the predominate leukocyte population detected in urine across all pools. **(C)** EpCAM^+^ cells detected in urine exhibited high C3 expression (tdTomato^+^), particularly in the two C3tdT-GF^C3:High^ pools enriched for EpCAM^+^ cells.

**Fig. S10.**
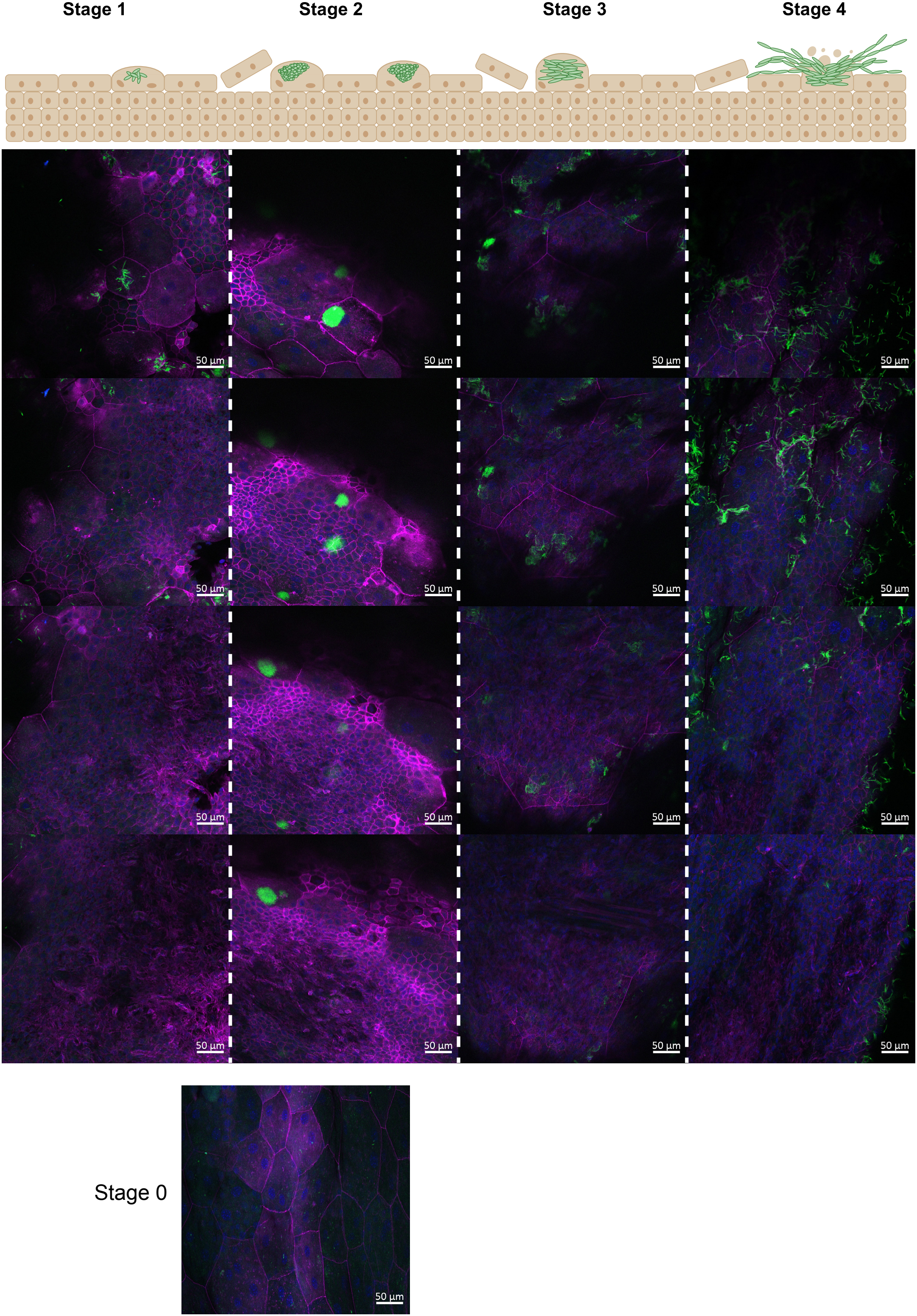
High-C3 and Low-C3 inducing microbiotas differentially modulate UTI89 pathogenesis in germ-free mice. These panels show additional Z-stack images corresponding to the representative images in Fig. 4F. The top image represents the bladder surface, with subsequent images progressing deeper into the epithelial tissue layers.

**Fig. S11.**
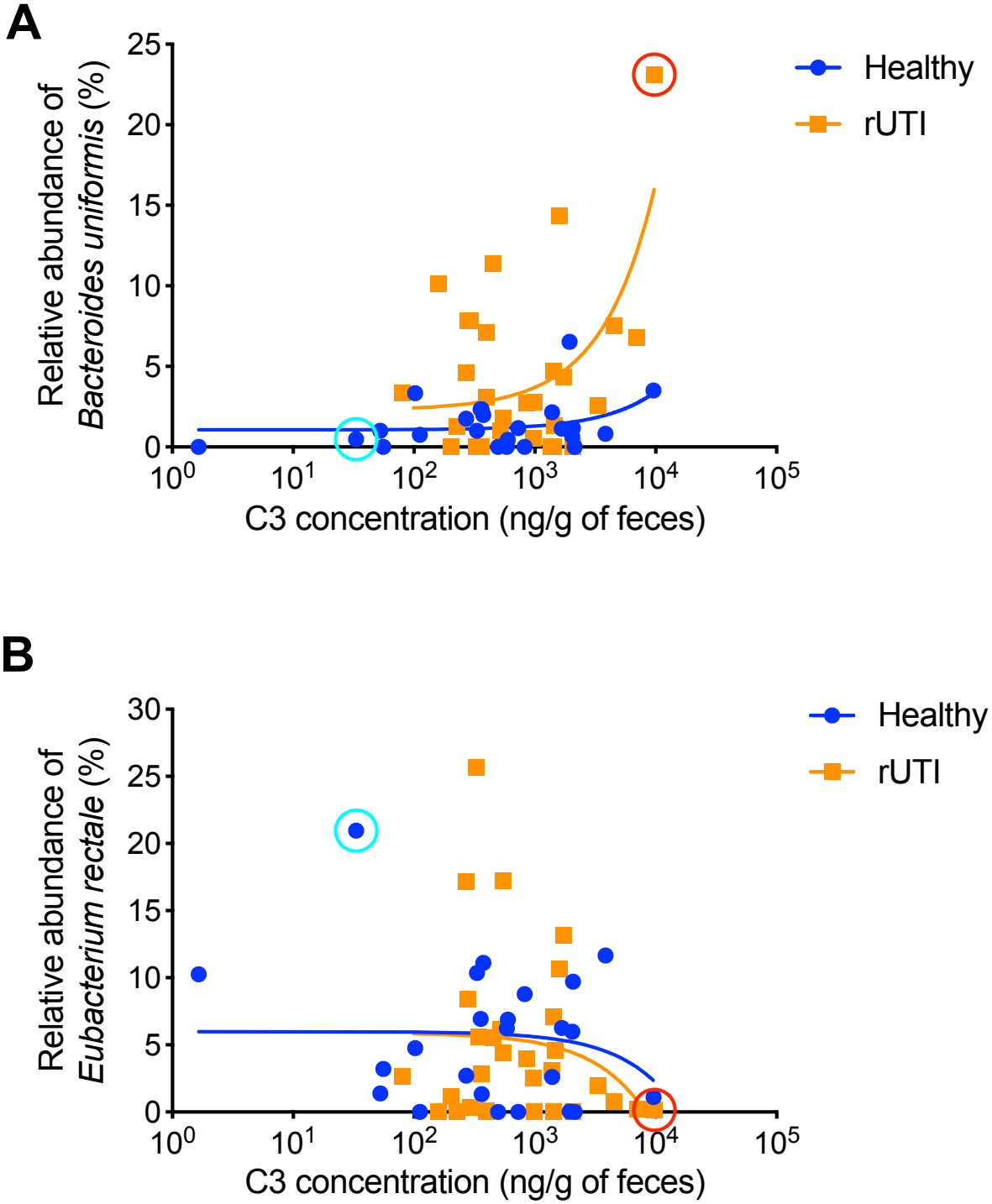
Human microbiota selection based on fecal C3 concentration and taxa abundance. Each plot shows fecal C3 concentration (X-axis) relative to the abundance of the indicated taxon (Y-axis). Circled samples were selected for mouse colonization experiments: Red; C3:High, Light blue; C3:Low. Blue and orange lines indicate linear regressions for each group. **(A)** Across all samples *B. uniformis* abundance positively associated with fecal C3 concentration (R^2^: 0.2166, F: 14.38, P-value 0.0004). **(B)** Across all samples *E. rectale* abundance showed a trend toward an inverse association with fecal C3 concentration (R^2^: 0.04444, F: 2.418, P-value 0.1260).

**Table S1.** Bacterial strains used in this study.

| **Strain** | **Resistance** | **Sources / Reference** |
|---|---|---|
| UTI89:HK:KanR | Kanamycin | Rosen et al., 2024 (*41*). |
| UTI89+pcom-GFP | Kanamycin | Justice et al. 2004 (*24*). |
| UTI89:ΔhlyA+pcom-GFP | Kanamycin | This work. Parent UTI89:ΔhlyA strain (*42*) transformed with pcom-GFP (*43*). |
| UTI89:ΔfimH:ΔhlyA | Chloramphenicol | This work. Parent UTI89:ΔfimH strain (*44*) with hlyA knockout performed via in vivo linear recombination (*45*). |

**Table S2.**
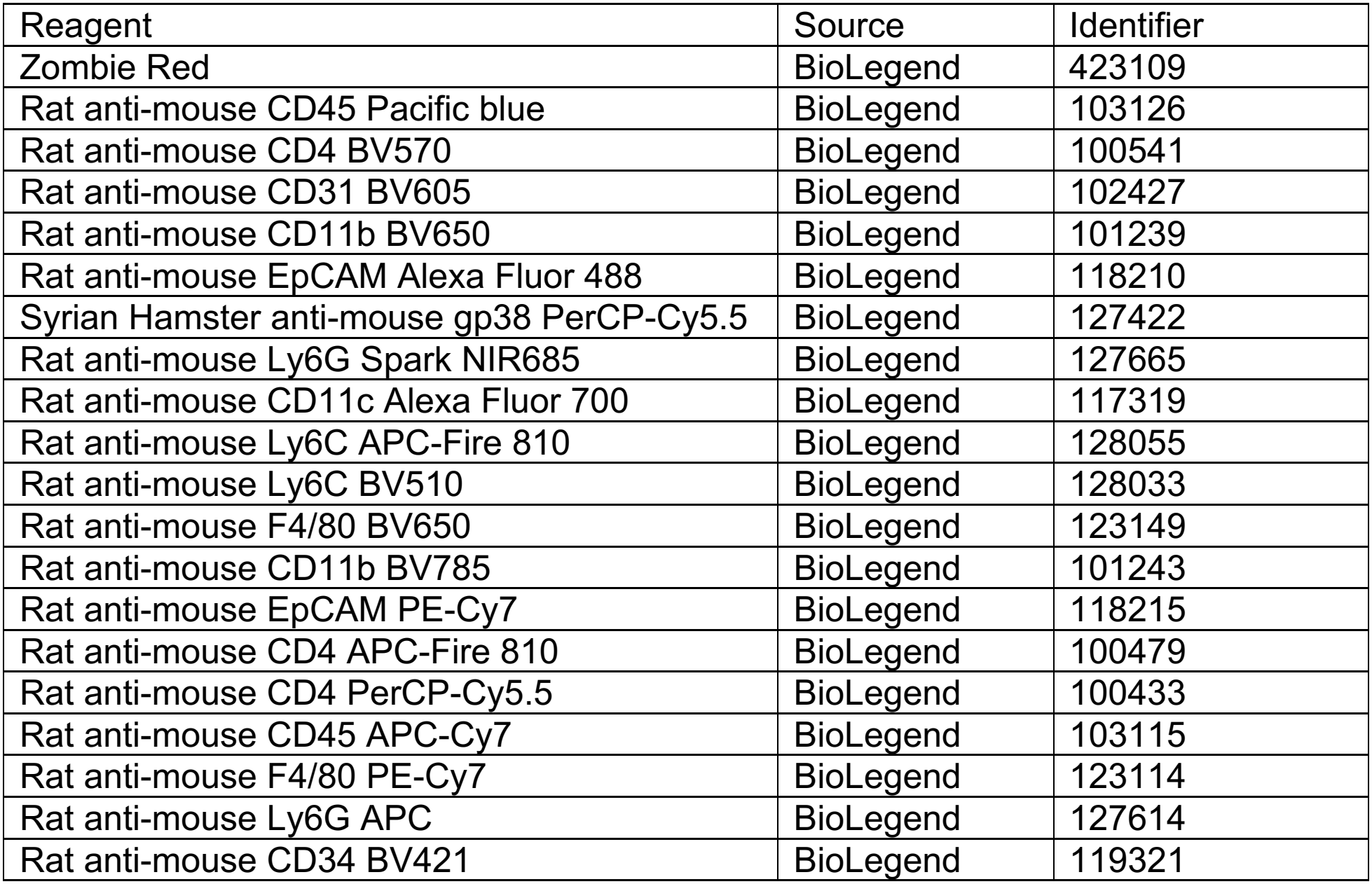
Flow cytometry antibodies.

**Movie S1**.

C3tdt-GF^PBS^ spatial distribution of C3 expression during bladder infection. Three-dimensional confocal Z-stack reconstructions generated with Imaris software show the spatial distribution of C3 expression during bladder infection. GFP-expressing UTI89 was observed on the bladder surface. C3 expression, visualized by tdTomato fluorescence, was detected in multiple tissue layers, including the superficial uroepithelial layer.

**Movie S2**.

C3tdt-GF^SPF^ spatial distribution of C3 expression during bladder infection. Imaging and reconstruction were performed using the same methods described for Movie S1.

**Data S1. (separate file)**

Taxonomic V4 sequencing data underlying figures 1A and S1. Processed and filtered mouse fecal and cecal inoculum data including amplicon sequence variant counts, taxonomic classification, and microbiota version.

**Data S2. (separate file)**

Differential gene expression data underlying fig. S4, uninfected bladder urothelial cells. Positive log2 fold-change values indicate increased expression in uninfected GF^SPF^ animals compared to uninfected GF^PBS^.

**Data S3. (separate file)**

Differential gene expression data underlying fig. S5A, infected bladder urothelial cells. Positive log2 fold-change values indicate increased expression in BEC4 compared to BEC3.

## References and Notes

1. J. L. Langner, K. F. Chiang, R. S. Stafford, Current prescribing practices and guideline concordance for the treatment of uncomplicated urinary tract infections in women. Am J Obstet Gynecol 225, 272 e271–272 e211 (2021).

2. C. Antimicrobial Resistance, Global burden of bacterial antimicrobial resistance in 2019: a systematic analysis. Lancet 399, 629–655 (2022).

3. B. Foxman, The epidemiology of urinary tract infection. Nat Rev Urol 7, 653–660 (2010).

4. A. L. Kau, P. P. Ahern, N. W. Griffin, A. L. Goodman, J. I. Gordon, Human nutrition, the gut microbiome and the immune system. Nature 474, 327–336 (2011).

5. A. J. McDermott, G. B. Huffnagle, The microbiome and regulation of mucosal immunity. Immunology 142, 24–31 (2014).

6. J. C. Clemente, J. Manasson, J. U. Scher, The role of the gut microbiome in systemic inflammatory disease. BMJ 360, j5145 (2018).

7. C. J. Worby et al., Longitudinal multi-omics analyses link gut microbiome dysbiosis with recurrent urinary tract infections in women. Nat Microbiol 7, 630–639 (2022).

8. G. G. Anderson et al., Intracellular bacterial biofilm-like pods in urinary tract infections. Science 301, 105–107 (2003).

9. M. R. Timm, S. K. Russell, S. J. Hultgren, Urinary tract infections: pathogenesis, host susceptibility and emerging therapeutics. Nat Rev Microbiol 23, 72–86 (2025).

10. M. A. Mulvey et al., Induction and evasion of host defenses by type 1-piliated uropathogenic Escherichia coli. Science 282, 1494–1497 (1998).

11. J. J. Martinez, M. A. Mulvey, J. D. Schilling, J. S. Pinkner, S. J. Hultgren, Type 1 pilus-mediated bacterial invasion of bladder epithelial cells. EMBO J 19, 2803–2812 (2000).

12. T. J. Hannan, I. U. Mysorekar, C. S. Hung, M. L. Isaacson-Schmid, S. J. Hultgren, Early severe inflammatory responses to uropathogenic E. coli predispose to chronic and recurrent urinary tract infection. PLoS Pathog 6, e1001042 (2010).

13. C. S. Reigstad, S. J. Hultgren, J. I. Gordon, Functional genomic studies of uropathogenic Escherichia coli and host urothelial cells when intracellular bacterial communities are assembled. J Biol Chem 282, 21259–21267 (2007).

14. S. Pajenda et al., Urinary C3 levels associated with sepsis and acute kidney injury-A pilot study. PLoS One 16, e0259777 (2021).

15. R. F. Leihof, K. L. Nielsen, N. Frimodt-Moller, Asymptomatic Bacteriuria (ABU) in Elderly: Prevalence, Virulence, Phylogeny, Antibiotic Resistance and Complement C3 in Urine. Microorganisms 9, (2021).

16. C. Tabula Sapiens et al., The Tabula Sapiens: A multiple-organ, single-cell transcriptomic atlas of humans. Science 376, eabl4896 (2022).

17. M. Wu et al., Gut complement induced by the microbiota combats pathogens and spares commensals. Cell 187, 897–913 e818 (2024).

18. M. Kolev et al., Diapedesis-Induced Integrin Signaling via LFA-1 Facilitates Tissue Immunity by Inducing Intrinsic Complement C3 Expression in Immune Cells. Immunity 52, 513–527 e518 (2020).

19. T. S. Springhall, Neil S.; Abe, Katsushige; Holers, V. Michael; Wan, Hong; Sacks, Steven H., Epithelial secretion of C3 promotes colonization of the upper urinary tract by *Escherichia coli*. Nature Medicine 7, (2001).

20. K. Li, M. J. Feito, S. H. Sacks, N. S. Sheerin, CD46 (membrane cofactor protein) acts as a human epithelial cell receptor for internalization of opsonized uropathogenic Escherichia coli. J Immunol 177, 2543–2551 (2006).

21. K. Li, W. Zhou, Y. Hong, S. H. Sacks, N. S. Sheerin, Synergy between type 1 fimbriae expression and C3 opsonisation increases internalisation of E. coli by human tubular epithelial cells. BMC Microbiol 9, 64 (2009).

22. T. Rana et al., Complement protective epitopes and CD55-microtubule complexes facilitate the invasion and intracellular persistence of uropathogenic Escherichia coli. J Infect Dis 209, 1066–1076 (2014).

23. S. K. Russell et al., Uropathogenic Escherichia coli infection-induced epithelial trained immunity impacts urinary tract disease outcome. Nat Microbiol 8, 875–888 (2023).

24. S. S. Justice et al., Differentiation and developmental pathways of uropathogenic Escherichia coli in urinary tract pathogenesis. Proc Natl Acad Sci U S A 101, 1333–1338 (2004).

25. T. J. Hannan et al., Inhibition of Cyclooxygenase-2 Prevents Chronic and Recurrent Cystitis. EBioMedicine 1, 46–57 (2014).

26. D. D. Lee et al., ADAPT-3D:accelerated deep adaptable processing of tissue for 3-dimensional fluorescence tissue imaging for research and clinical settings. Sci Rep 15, 31841 (2025).

27. G. Mora-Bau et al., Macrophages Subvert Adaptive Immunity to Urinary Tract Infection. PLoS Pathog 11, e1005044 (2015).

28. N. G. Wilson et al., The gut microbiota of people with asthma influences lung inflammation in gnotobiotic mice. iScience 26, 105991 (2023).

29. G. Hazan et al., Age-Dependent Reduction in Asthmatic Pathology through Reprogramming of Postviral Inflammatory Responses. J Immunol 208, 1467–1482 (2022).

30. B. J. Callahan et al., DADA2: High-resolution sample inference from Illumina amplicon data. Nat Methods 13, 581–583 (2016).

31. M. Chuvochina et al., SILVA in 2026: a global core biodata resource for rRNA within the DSMZ digital diversity. Nucleic Acids Res 54, D334–D341 (2026).

32. E. Bolyen et al., Reproducible, interactive, scalable and extensible microbiome data science using QIIME 2. Nat Biotechnol 37, 852–857 (2019).

33. P. J. McMurdie, S. Holmes, phyloseq: an R package for reproducible interactive analysis and graphics of microbiome census data. PLoS One 8, e61217 (2013).

34. A. Subramanian et al., Gene set enrichment analysis: a knowledge-based approach for interpreting genome-wide expression profiles. Proc Natl Acad Sci U S A 102, 15545–15550 (2005).

35. A. Liberzon et al., The Molecular Signatures Database (MSigDB) hallmark gene set collection. Cell Syst 1, 417–425 (2015).

36. A. S. Castanza et al., Extending support for mouse data in the Molecular Signatures Database (MSigDB). Nat Methods 20, 1619–1620 (2023).

37. F. Krueger, Trim Galore! Consistent adapter and quality trimming for FASTQ files. https://github.com/FelixKrueger/TrimGalore. (2017).

38. F. Beghini et al., Integrating taxonomic, functional, and strain-level profiling of diverse microbial communities with bioBakery 3. Elife 10, (2021).

39. S. Andrews, FastQC: A quality control tool for high throughput sequence data. https://github.com/s-andrews/FastQC. (2010).

40. A. Blanco-Miguez et al., Extending and improving metagenomic taxonomic profiling with uncharacterized species using MetaPhlAn 4. Nat Biotechnol 41, 1633–1644 (2023).

41. A. L. Rosen et al., Secretory leukocyte protease inhibitor protects against severe urinary tract infection in mice. mBio 15, e0255423 (2024).

42. K. Nagamatsu et al., Dysregulation of Escherichia coli alpha-hemolysin expression alters the course of acute and persistent urinary tract infection. Proc Natl Acad Sci U S A 112, E871–880 (2015).

43. B. P. Cormack, R. H. Valdivia, S. Falkow, FACS-optimized mutants of the green fluorescent protein (GFP). Gene 173, 33–38 (1996).

44. S. L. Chen et al., Positive selection identifies an in vivo role for FimH during urinary tract infection in addition to mannose binding. Proc Natl Acad Sci U S A 106, 22439–22444 (2009).

45. K. A. Datsenko, B. L. Wanner, One-step inactivation of chromosomal genes in Escherichia coli K-12 using PCR products. Proc Natl Acad Sci U S A 97, 6640–6645 (2000).

